# Modeling Focal Cardiac Fibrosis with Engineered Heart Tissues to Assess Cardiac Therapeutics

**DOI:** 10.64898/2026.11.30.769760

**Authors:** Mackenzie C. Obenreder, Arianna McCarty, Connor Amelung, Lisa A. Freeburg, Abhishek P. Dhand, Sharon Gerecht, Francis G. Spinale, Leslie A. Leinwand, Jason A. Burdick

## Abstract

Cardiac fibrosis is a process of pathological extracellular matrix (ECM) remodeling present in nearly all forms of cardiac diseases that contributes to heart failure, yet no FDA-approved therapies exist to reduce or inhibit its progression. Despite rapid progress in the development of engineered heart tissues (EHTs) to model cardiac disease and support drug development, there have been limited efforts to introduce the focal fibrosis observed in diseases such as myocardial infarction into EHTs. Here, we report a new EHT model of focal fibrosis (F.F.) that replicates the dimorphic nature of the cell populations and structure in the post-MI heart, including a fibrotic region (via a spheroid of primarily human cardiac fibroblasts) surrounded by functional myocardium (via human iPSC-derived cardiomyocytes within collagen). This spatial organization is retained throughout culture and results in regionally distinct collagen deposition and tissue stiffness, impaired EHT function and calcium handling, and altered fibrotic gene expression. The F.F. EHTs recapitulate dynamic aspects of the pathophysiological progression of cardiac fibrosis, exemplified by the spatiotemporal expression of an important marker of fibrosis, fibroblast activation protein (FAP). FAP was targeted within the F.F. EHTs via the clinical inhibitor talabostat, which improved cardiac functionality and reduced fibrotic ECM deposition and tissue stiffness in the EHTs.

## Introduction/Main

Cardiovascular disease is the leading cause of death worldwide. In the US alone, it is implicated in 1 out of 3 deaths and carries an annual economic burden of $168 billion dollars^1–3^. Cardiac fibrosis is found within nearly all cardiac diseases and is a result of excessive extracellular matrix (ECM) deposition by activated fibroblasts, such as myofibroblasts, which leads to pathogenic changes to the heart^4–6^. Specifically, cardiac fibrosis is associated with impaired functional capacity of the myocardium, disrupted calcium handling and electrophysiological conduction, increased collagen deposition and tissue stiffness, and increased fibrotic gene expression.

There are two types of cardiac fibrosis — *interstitial fibrosis*, which involves relatively uniform collagen deposition throughout the myocardium and is often associated with a variety of genetic diseases, and *focal or replacement fibrosis*, which is characterized by regional changes in collagen deposition^7^. Focal fibrosis typically occurs after an injury such as myocardial infarction (MI), where regional cardiomyocyte death initiates an inflammatory cascade that results in fibroblasts activating and depositing collagen within the damaged region to prevent structural failure of the myocardial wall^8^. While this initial ECM deposition is considered advantageous, extended disruption in myocardial tissue mechanics and contractility result in fibrotic pathogenesis throughout the heart, cardiac dysfunction, and even death^9^. Despite the clinical importance, this pathophysiology is not fully understood and there are no approved methods to directly target the biological processes that result in cardiac fibrosis and current treatments are primarily focused upon symptomatic relief rather than preventative of fibrosis progression^10,11^. Thus, there is an urgent need to develop new platforms that can recapitulate and clarify the pathogenesis of cardiac fibrosis and enable therapeutic discovery.

In vitro models are commonly used as alternatives to traditional cell culture platforms and animal models to allow a better understanding of cardiac physiology and pathology^2^. One class of models is engineered heart tissues (EHTs), which are commonly fabricated as a two-pillar or wire platform that allows human induced pluripotent stem cell (iPSC)-derived cardiomyocytes to naturally align into a physiologically relevant structures and allows for monitoring of important functions such as contractility^12–14^. EHTs are an advantageous platform that have been used to model numerous cardiac diseases, from genetic mutations to arrhythmias, providing insight into disease mechanisms and drug responses^15–19^. EHTs have advanced to model interstitial cardiac fibrosis via the addition of biological signals such as transforming growth factor-β (TGFβ) to activate incorporated human cardiac fibroblasts (HCFs)^20–22^; however, they have been limited in their representation of conditions involving the spatial heterogeneity of cells and ECM, such as with MI^23^.

Focal fibrosis has been introduced via the induction of regional cardiomyocyte death within an EHT, yet this model lacked many of the key metrics of scar tissue formation and maturation^24^. Other EHT models have introduced spatial control of CM and HCF cell populations to replicate the distinct infarct, border-zone, and remote regions after MI; however these models require complex fabrication methods of 3D bioprinting cell spheroids or microfluidic chips, lack the recapitulation of native myocardial structure, and are limited in their high-throughput potential and accessibility^25,26^. As another example, Wang et. al utilized the Biowire platform to create a focal fibrosis model of a “normal” myocardium next to a fibroblast-dense fibrotic side that displayed decreased functionality and calcium handling; however, the tissues did not respond to antifibrotic drugs once the scar was formed^27^. These models also do not explore the dynamic and complex fibroblast population that is essential for elucidating fibrotic pathogenesis that is relevant to a clinical setting, as well as delve into their ability to recapitulate other key aspects of focal fibrosis such as tissue stiffness, transcriptional changes, and inflammatory signaling.

Along with the advances in EHT models, our understanding of cardiac fibroblasts that are important within fibrosis has advanced. For example, α-smooth muscle actin is commonly the marker used to identify myofibroblasts within in vitro fibrosis models; however it is known that these myofibroblasts only make up a portion of the fibroblasts involved in scar formation post-MI^28^. Recently, it has been discovered that fibroblast activation protein (FAP)/periostin expressing fibroblasts, distinct from myofibroblasts, are greatly upregulated in the heart after infarction and during heart failure in animals and humans^10^. FAP, a type-II transmembrane serine protease that is expressed in activated fibroblasts during wound healing^29,30^, has emerged as an enzyme of interest in cardiac fibrosis due to its highly specific spatiotemporal expression within the infarct region of the post-MI heart^10,29–31^. Importantly, studies have shown that the inhibition of FAP post-MI reduces markers of cardiac fibrosis and improves cardiac function^32^. However, there is still a limited understanding of how FAP contributes to cardiac fibrosis progression or how FAP inhibition disrupts this pathological process to restore or improve myocardial function, likely as no EHT models have specifically investigated FAP.

To address this gap, we have developed a new EHT platform that replicates key markers of cardiac focal fibrosis, including spatially varied cell populations and ECM, as well as alterations in cardiac function (Fig. 1a). To generate our EHTs, we built on a previously developed one-step fabrication method that uses Digital Light Processing (DLP) 3D printing to produce hydrogel molds. These molds are filled with collagen gels containing desired cell populations that compact during culture to form anisotropic and contractile tissues^33^. Specifically, focal fibrosis (F.F.) EHTs are generated by manipulating the spatial deposition of human cardiac fibroblasts (HCFs) within tissues. In this work, we investigate the recapitulation of focal cardiac fibrosis in EHTs through characterization of functional, electrophysiological, structural, and transcriptional markers, and assess both FAP expression and functional response to a clinical FAP inhibitor to provide proof of concept of our model’s ability to be utilized for pathological pathway elucidation and therapeutic discovery (Fig 1b).

**Fig. 1:**
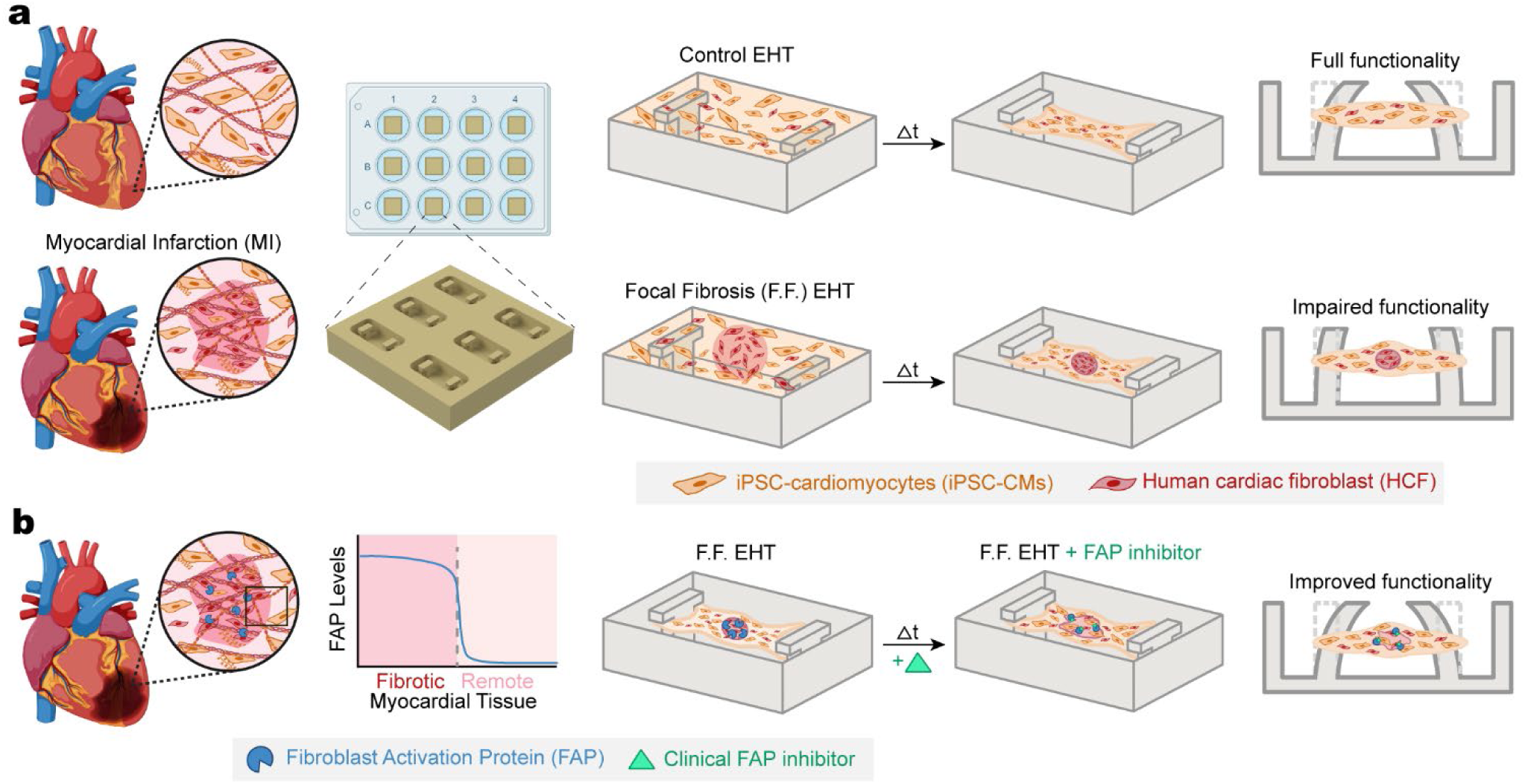
Fabrication of an engineered heart tissue (EHT) that represents focal cardiac fibrosis. **a**, Graphical depiction of the regional differences in fibroblast populations in the myocardium after MI, including increased collagen deposition (left); the EHT platform where poly(ethylene glycol) hydrogel molds are produced with digital light processing and designed to fit in a 12-well plate for ease of scalability (middle); and the fabrication of EHTs (right) that are either Control tissues (top) or focal fibrosis (F.F.) tissues (bottom). The dispersion of human cardiac fibroblasts (HCFs) within the Control and F.F. EHTs recapitulates the expected cell populations within physiological and pathological post-MI myocardium EHTs, respectively, as well as changes in their functional capacity. **b**, Graphical depiction of the spatial presentation of FAP within the heart after MI localized to the infarct region, correlating to the fibrotic region of the F.F. EHT. The model was used to understand the influence of an FAP inhibitor on tissue function and as proof of concept of the platform to model the therapeutic response of pathological tissues to drugs.

## Results

### Introduction of Cardiac Fibroblasts into an EHT Model

To generate our EHT model, we used a previously developed method where poly(ethylene glycol) diacrylate (PEGDA) hydrogel molds are DLP-printed with multiple wells, each consisting of two flexible pillars that guide the anisotropic compaction of cell-laden collagen gels to form aligned myocardial tissue^33^. The PEGDA hydrogels exhibit a Young’s modulus of 35.4 ± 4.8 kPa, a tensile modulus of 43.9 ± 1.0 kPa, and a stiffness coefficient of 0.24 µN µm^-1^ (Supplemental Fig. 1), soft enough to prevent pathological changes^33^. Within these molds, cardiac cells were mixed within a type I collagen gel supplemented with Geltrex basement membrane to form the EHT. Given the multicellular nature of native myocardial tissue, where about 50% of cells are cardiomyocytes (CMs) and 15% are cardiac fibroblasts^34,35^ and the known advantages of co-culture on EHT function^20,36–38^, we introduced human cardiac fibroblasts (HCFs) into the iPSC-CM EHTs to mimic the native myocardium and provide a physiological population of fibroblasts before exploring fibrosis. Specifically, EHTs were formed using iPSC-CMs alone (0% HCFs) or co-cultured with 10% or 25% HCFs with a total cellular concentration held constant at 1x10^7^ cells mL^-1^ (Supplemental Fig. 2).

The EHTs were cultured for 24 days and exhibited compaction and spontaneous synchronous beating within the first week of culture (Fig. 2a). Fluorescence images of day 24 tissues indicate that the iPSC-CMs and HCFs remained homogeneously mixed throughout the EHTs with the iPSC-CMs comprising the majority of the tissue (Fig. 2b). There was limited cellular proliferation by day 24 in the EHTs both with and without HCFs, as indicated by < 2% of cells positive for the proliferation marker Ki-67 (Supplemental Fig. 3). As expected from the contractile behavior of fibroblasts^12,36^, the addition of HCFs increased tissue compaction as well as cellular and collagen alignment (Fig. 2c,d and Supplemental Fig. 4 and 5). Moreover, EHTs co-cultured with 10% and 25% HCFs displayed greater sarcomere alignment and visual α-actinin organization compared to 0% HCF (Extended Data Fig. 1).

**Fig. 2:**
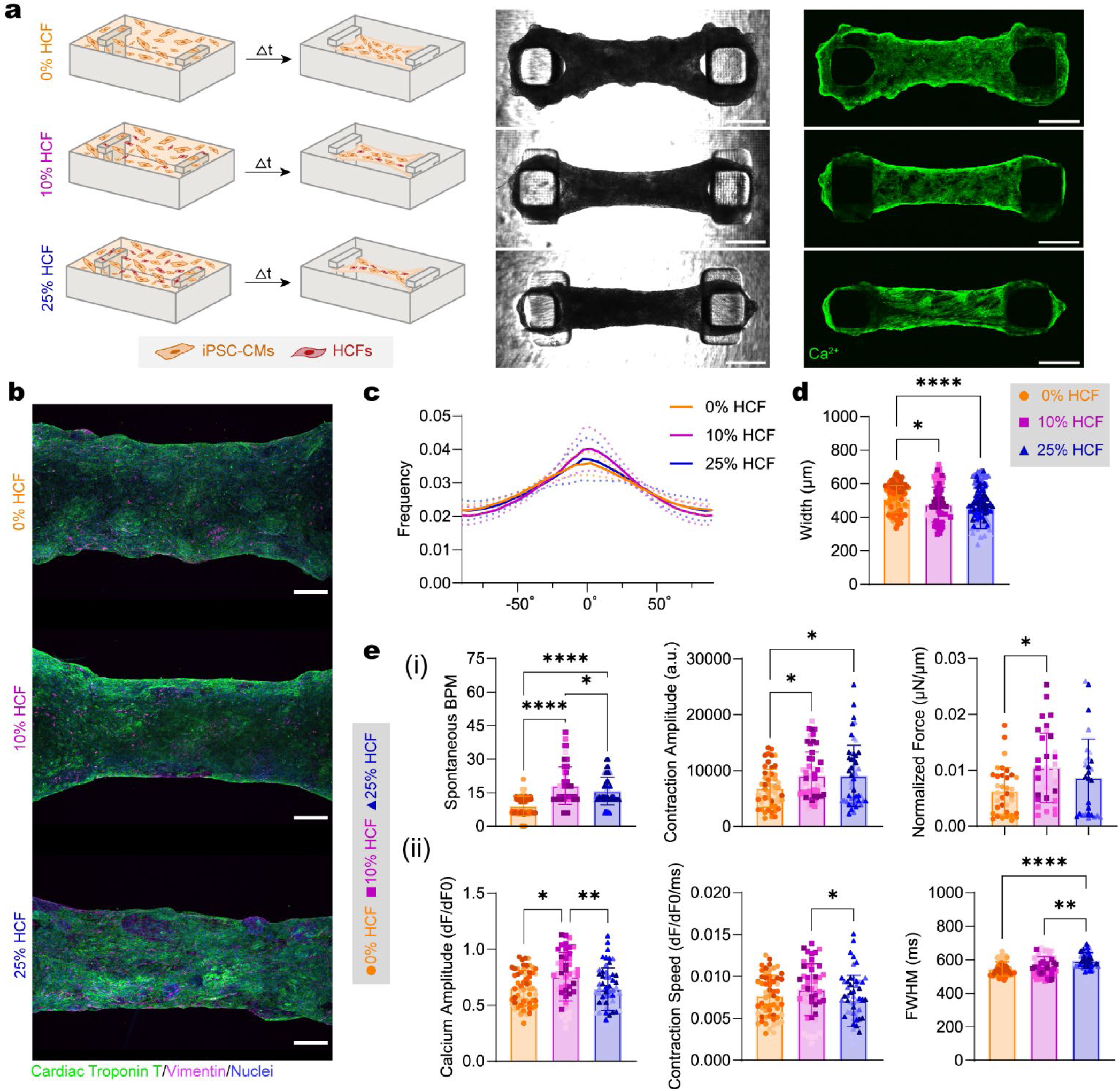
The addition of human cardiac fibroblasts increases EHT compaction and functionality. **a**, Schematic of EHTs formed with three concentrations of HCFs (top: 0% HCF, middle: 10% HCF, bottom: 25% HCF) (left) and representative brightfield (center) and Cal-520 intracellular calcium stained (right) images of EHTs after 24 days of culture. Scale bars: 500 µm. **b**, Representative confocal images of EHTs on day 24 showing homogeneous organization of iPSC-cardiomyocytes (cTnT; green) and HCFs (vimentin; purple). Scale bars: 200 µm. **c**, Quantification of EHT alignment through frequency distribution of phalloidin immunofluorescence staining as a function of direction. Solid lines represent mean values and dotted lines represent standard deviation. **d**, Quantification of EHT width measured from the center line of tissues from a top-down view. **e**, Quantification of (i) brightfield contractility (spontaneous BPM, contraction amplitude, force normalized to tissue width) and (ii) calcium handling (calcium amplitude, contraction speed, full-width-half-max (FWHM)) through Cal-520 intracellular calcium flux. Data are mean ± SD, N = 6, n ≥ 4 tissues, *p<0.05, **p<0.01, ****p<0.0001, one-way ANOVA followed by Tukey’s *post hoc* test.

The addition of HCFs also increased spontaneous contraction as assessed by beats per minute (BPM) when compared to 0% HCF EHTs at day 24, and the 10% HCF EHTs had significantly higher BPM than the 25% HCF EHTs (Fig. 2e i). EHT functionality and calcium handling was measured using brightfield contraction and intracellular calcium fluorescent intensity imaging while the tissues were electrically stimulated at 1 Hz frequency. Both 10% HCF and 25% HCF conditions showed significantly greater contraction amplitude than the 0% HCF condition; however, only the 10% HCF EHTs exhibited a greater force of contraction (Fig. 2e i). Additionally, 10% HCF had the largest calcium transient amplitude of all the conditions. 25% HCF EHTs showed impaired calcium handling as measured through decreased contraction speed and increased full-width-half-max of the calcium transient (Fig. 2e ii). Overall, these results indicate that the addition of a moderate 10% HCFs to EHTs improves myocardial tissue structure and functional capacity, while 25% HCFs potentially impedes iPSC-CM calcium handling. Therefore, EHTs consisting of 90% iPSC-CMs and 10% HCFs will be considered our Control EHTs representing physiological myocardium.

### Formation of a Focal Cardiac Fibrosis EHT Model

After establishing a Control EHT with 90% iPSC-CMs and 10% HCFs, we next sought to generate a focal cardiac fibrosis model with spatially defined regions of fibrotic and remote regions. To achieve this, we manipulated the spatial deposition of HCFs within our EHTs to replicate the cell population change that occurs post-MI, where fibroblasts activate and rapidly deposit collagen within an infarct region^4^. Using a ratio of cells of 90% HCFs and 10% iPSC-CMs, we attempted different methods to create a fibrotic region, including (i) seeding a fibrotic cell-suspension in uncrosslinked ECM into the center of the Control EHT after crosslinking, (ii) generating a fibrotic cell-only spheroid and seeding it into the Control EHT before crosslinking, and (iii) generating a fibrotic cell-laden ECM spheroid that is crosslinked and compacted before seeding into the Control EHT during crosslinking. We observed through cell-tracker dyes that only the HCFs from the third method retained their location, whereas the other methods resulted in the migration of HCFs throughout the EHT (Supplemental Fig. 6). Thus, this method was used to form the Focal Fibrosis (F.F.) EHTs.

To generate the F.F. EHT, we first formed fibrotic cell-ECM spheroids over 48 hours (5000 cells, 9:1 quiescent HCF to iPSC-CM ratio) with a mean diameter of 483.5 ± 56.54 µm (Supplemental Fig. 7) and then introduced them to the gelling collagen solution during EHT formation. Total cell count per tissue was matched between Control and F.F. EHTs. Both conditions compacted over 24 days of culture, with the embedded spheroid in the F.F. EHT remaining visible throughout. Formation and retention efficiency exceeded 97% across the culture period (Fig. 3a, Supplemental Fig. 7). Each F.F. EHT comprises two distinct regions: a fibroblast-rich fibrotic region (FR) corresponding to the embedded spheroid, and a surrounding remote region (RR) composed predominantly of iPSC-CMs with sparse HCFs (Fig. 3b). These distinct regions were confirmed via immunofluorescence staining for iPSC-CMs (cTnT) and HCFs (Vimentin) (Fig. 3c).

**Fig. 3:**
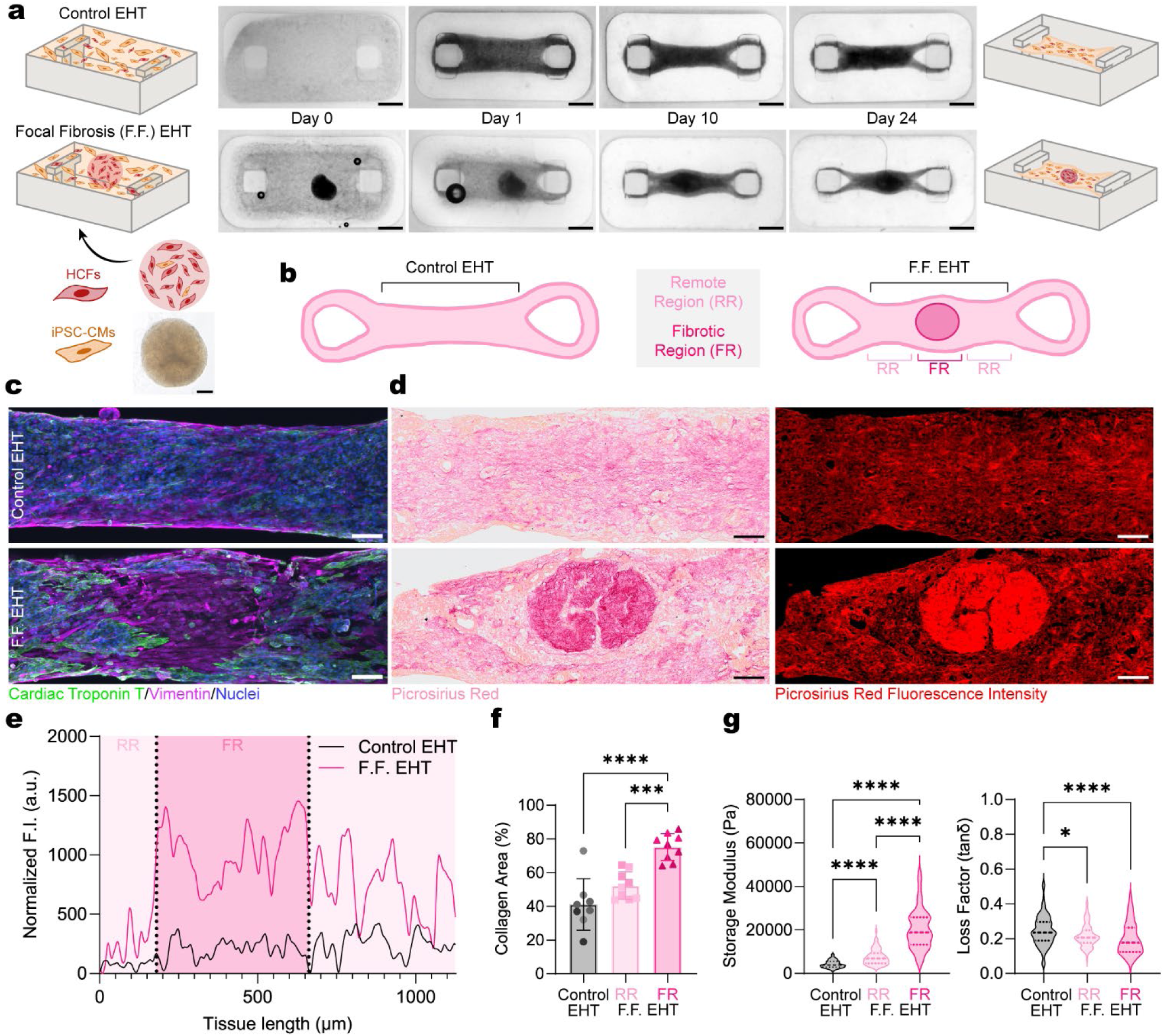
Development of an EHT model of focal cardiac fibrosis that recapitulates the scarred myocardial structure post-MI. **a**, Schematic and stereoscope images of the Control EHT (top) and F.F. EHT (bottom) compacting over 24 days of culture. The F.F. EHT schematic depicts the formation of the fibrotic spheroid that is cultured for 2 days prior to EHT seeding. Scale bars for EHTs: 500 µm. Scale bar for spheroid: 200 µm. **b**, Schematic of Control and F.F. EHTs, indicating a distinct remote region (RR) and fibrotic region (FR) within an F.F. EHT. **c**, Representative confocal images of the EHTs on day 24 showing homogeneous organization of iPSC-cardiomyocytes (cTnT; green) and HCFs (vimentin; purple) in the Control EHT and a spatially defined region of HCFs in the FR of the F.F. EHT. **d**, Representative picrosirius red images of EHTs in brightfield (left) and Texas Red (right) channels. (c,d) Scale bars: 200 µm. **e**, Mapping of PSR fluorescent intensity (F.I.) across EHT length. **f**, Quantification of collagen percent area from PSR Texas Red images. **g**, Quantification of tissue stiffness metrics (storage modulus, loss factor) from atomic force microscopy (AFM) measurements. Data are mean ± SD, N = 3, n ≥ 3 tissues, *p<0.05, ***p<0.001, ****p<0.0001, one-way ANOVA followed by Tukey’s *post hoc* test.

While the spatial manipulation of HCFs sets up the first aspect of focal fibrosis, the key phenotypic markers that define fibrosis are increased ECM and collagen deposition and increased tissue stiffness. As such, picrosirius red (PSR) staining was used to confirm the spatially distinct fibrillar collagen within the F.F. EHTs (Fig. 3d). When auto-fluorescent intensity of the fibrillar collagen^39^ was plotted across the length of the tissues, the F.F. EHT showed heterogeneous collagen distribution with a sharp increase in intensity within the FR, whereas the intensity was consistent across Control EHTs (Fig. 3e). The collagen percent area was significantly greater in the F.F. EHT FR than the RR of the same EHTs, as well as when compared to Control EHTs (Fig. 3f). This was generally consistent over time, with an exception on day 17 where the RR collagen area was greater than the Control EHT and non-significantly different than the FR, which could be due to collagen turnover at later timepoints of fibrosis^9,40^ (Extended Data Fig. 2a, b). Only the fibrotic region showed a significant increase in collagen deposition over time, while Control EHT and remote region levels remained steady (Extended Data Fig. 2c).

In addition to collagen deposition, oscillatory atomic force microscopy (AFM) was used to assess tissue stiffness throughout the F.F. EHTs. The F.F. EHT fibrotic regions exhibited the greatest storage modulus (E’) at 20.4 ± 9.4 kPa, which was significantly greater than the remote regions (7.5 ± 3.6 kPa) or the Control EHTs at 4.2 ± 1.7 kPa (Fig. 3g). Both regions of the F.F. EHTs had a significantly lower Loss Factor (tanδ) than Control EHTs, indicating an expected decreased viscoelasticity in the fibrotic tissue (Fig. 3g).

Aside from mechanical stiffening of the myocardium, excess deposition of ECM during fibrosis also contributes to pathogenic changes in the heart that include impaired functional capacity and electrical decoupling of the cardiomyocytes in the infarct region to the surrounding functional tissue, which can increase the risk of arrhythmias and mortality in patients^4,41^. While our F.F. EHTs express the desired spatial structural changes, we wanted to ascertain the impact of the fibrotic region on myocardial function (Fig. 4a,b). The F.F. EHTs expressed increased spontaneous beating, as well as reduced contractility during stimulation at 1Hz frequency when compared to Control EHTs. Specifically, the contraction amplitude and force of contraction of F.F. EHTs were both significantly reduced compared to Control EHTs at 50% and 69% reduction, respectively (Fig. 4c (i) and Supplemental Video 1). Interestingly, the contraction duration of F.F. EHTs was also significantly decreased, which could be attributed to the shorter contractile distance (Fig. 4c(i)). Further, F.F. EHTs showed disrupted calcium handling through significantly reduced calcium amplitude and contraction speed (Fig. 4c (ii)). The fibrotic region calcium transients showed electrical disruption of cardiomyocytes with an asynchronous fluorescent signal when compared to the remote region and Control EHTs that had synchronous signals (Fig. 4d). Overall, the F.F. EHTs express similar disrupted functional and calcium handling that is observed within myocardial tissue post-MI^42^.

**Fig. 4:**
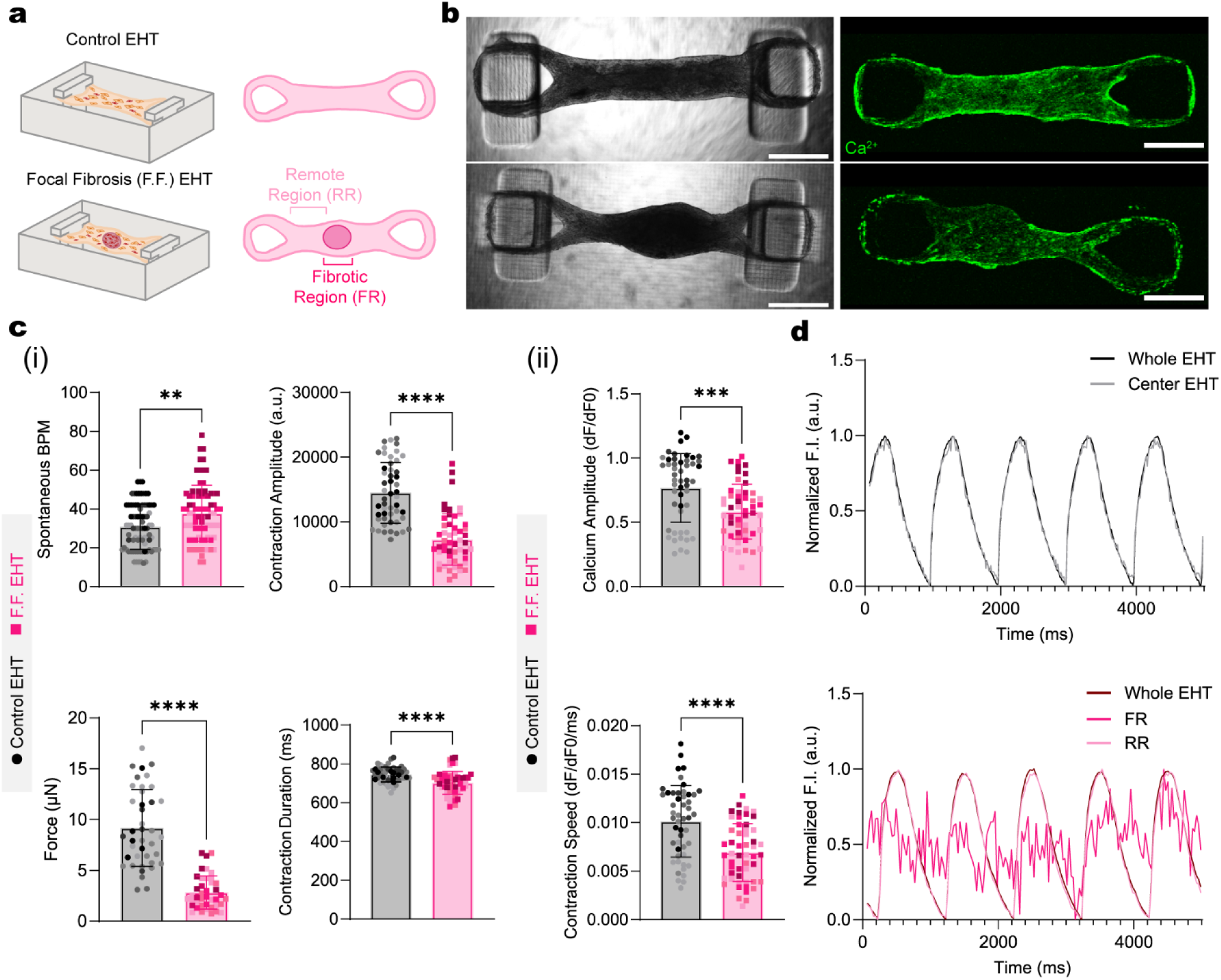
F.F. EHTs exhibit impaired functional capacity and calcium handling. **a**, Schematics and **b**, representative brightfield (left) and Cal-520 intracellular calcium stained (right) confocal images of day 24 Control (top) and F.F. (bottom) EHTs. Scale bars: 500 µm. **c**, Quantification of (i) brightfield contractility (spontaneous BPM, contraction amplitude, force, contraction duration) and (ii) calcium handling (calcium amplitude, contraction speed) of the whole EHTs. Data are mean ± SD, N = 5, n ≥ 3 tissues, **p<0.01, ***p<0.001, ****p<0.0001, Welch’s t-test with two-tailed criteria. **d**, Representative normalized calcium transient fluorescent intensity (F.I.) of both the whole EHTs and center regions (Control EHT, top) or FR and RRs (F.F. EHT, bottom) while tissues were electrically stimulated at 1 Hz frequency.

### Gene Expression Over Time within the Focal Cardiac Fibrosis EHT Model

Focal fibrosis in vivo progresses through three phases: acute inflammation, subacute proliferation with rapid matrix deposition by activated myofibroblasts, and maturation, during which the matrix is crosslinked as myofibroblast activity subsides^43–45^. To evaluate whether the F.F. EHTs recapitulate these dynamics transcriptionally, we performed bulk RNA sequencing on F.F. EHTs at days 0 (1 hour after seeding), 10, and 24 (Fig. 5a). Day 0 provides a useful baseline, though a portion of the signal may reflect an acute cellular response to the seeding.

**Fig. 5:**
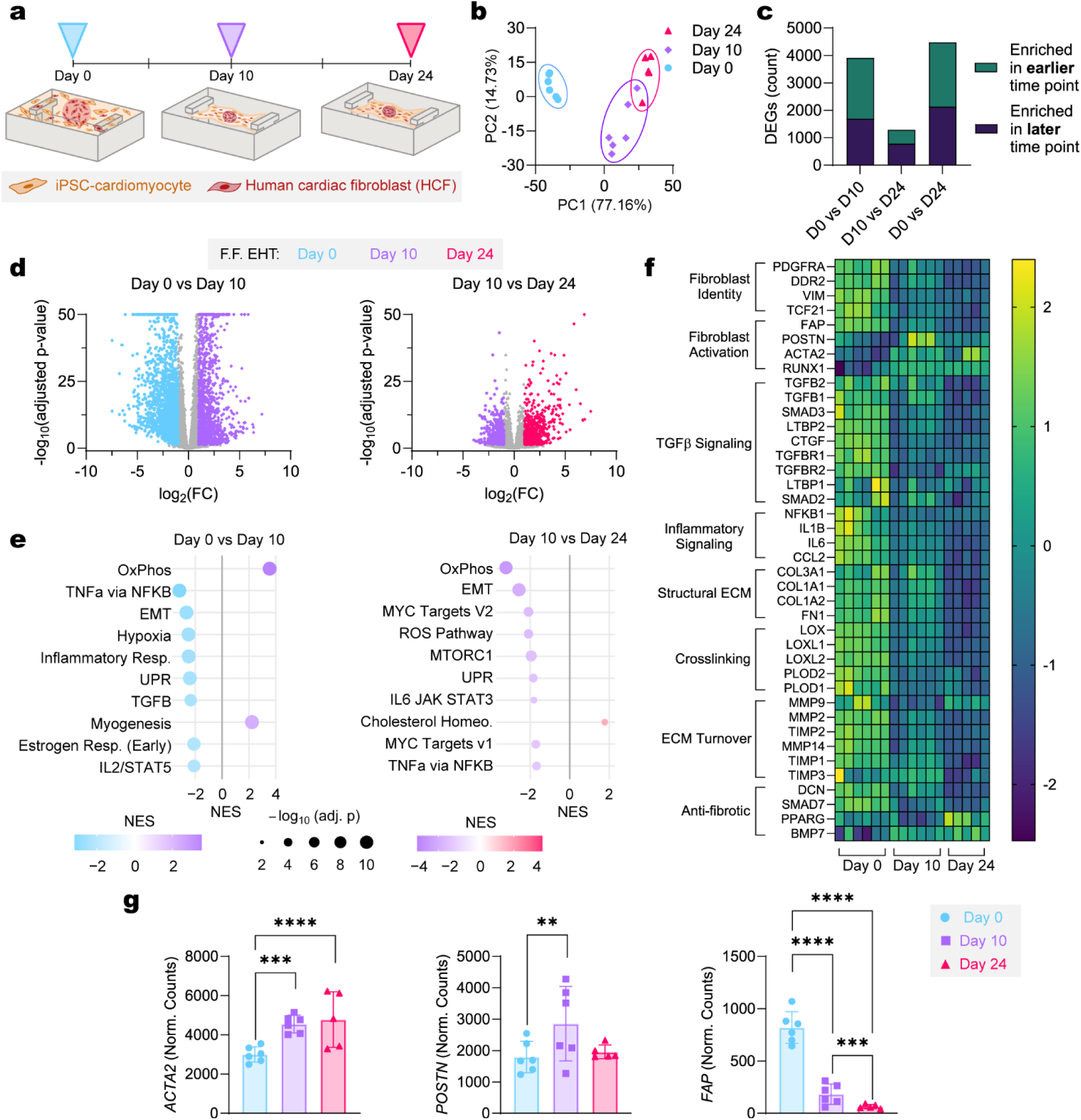
Transcriptional profiling of F.F. EHTs reveals early fibrotic activation followed by resolution and maturation. **a**, Schematic of F.F. EHT timeline of compaction and harvesting for bulk RNA sequencing analysis. **b**, Principal component analysis of variance-stabilized counts. **c**, Number of significantly differentially expressed genes (DEGs) between timepoints (FDR ≤ 0.05, |log_2_FC| ≥ 1) for each pairwise comparison. **d**, Volcano plots of pairwise comparisons showing significant (colored) and nonsignificant (grayed) DEGs, -log_10_(FDR) > 50 are capped at 50 for visualization. **e**, Gene set enrichment analysis against MSigDB Hallmark gene sets showing the top 10 pathways by |NES| (FDR ≤0.05). **f**, Heat map of row-scaled z-scores on variance-stabilized counts for a curated panel of fibrosis-associated genes. **g**, DESeq2 normalized counts of activated fibroblast markers *ACTA2, POSTN,* and *FAP*. Data are mean ± SD, N = 3, n = 3, each with 20 pooled tissues, **p<0.01, ***p<0.001, ****p<0.0001, likelihood ratio test across all timepoints followed by pairwise Wald tests with Benjamini-Hochberg correction.

Samples clustered primarily by timepoint (Fig. 5b), and transcriptional changes were concentrated early: 3,910 differentially expressed genes (DEGs) were identified between days 0 and 10, whereas only 1,293 were identified between days 10 and 24 (Fig. 5c,d). This mirrors in vivo wound healing, in which most transcriptional reprogramming occurs during the inflammatory and proliferative phases, whereas the maturation phase is comparatively quiescent^46^.

We next performed gene set enrichment analysis (GSEA) against the Hallmark gene sets^47^. Relative to day 10, day 0 tissues were enriched for inflammatory and stress-response programs, with upregulation of immediate-early and inflammatory genes such as *FOS*, *IL6*, *IL11*, and *PTGS2* (Fig. 5e, Extended Data Fig. 3a,c). Concurrent enrichment of TGF-β signaling and EMT suggests active fibroblast-to-myofibroblast transition (Fig. 5e). By day 10, the profile had shifted toward proliferation and tissue assembly, with enrichment for oxidative phosphorylation and myogenesis relative to day 0 and for MYC targets relative to day 24 (Fig. 5e). Oxidative phosphorylation peaked at day 10, whereas myogenesis increased steadily (Extended Data Fig. 3d), suggesting that the metabolic peak reflects tissue assembly rather than contraction alone. Between days 10 and 24, inflammatory and proliferative pathways continued to decline without re-emergent activation (Fig. 5e, right).

A curated panel of cardiac fibrosis genes agreed with the Hallmark analysis. Fibroblast identity, structural ECM, TGF-β pathway, inflammatory, collagen crosslinking and ECM turnover genes, including FAP, all peaked at day 0 and declined significantly thereafter (Fig. 5f,g; Extended Data Fig. 4a–c). Loss of fibroblast identity markers accompanies myofibroblast conversion in vivo^10^. Consistent with this, the myofibroblast effectors ACTA2 (α-SMA) and POSTN (periostin) rose significantly by day 10 (Fig. 5f,g). POSTN then returned toward baseline, whereas ACTA2 remained elevated, mirroring the transient periostin response and persistent a-SMA-positive myofibroblasts of maturing scars in vivo.

Collagen expression showed a similar transition from active deposition to maturation. Fibrillar collagens were highest at day 0, whereas network-forming type IV, FACIT and membrane-associated collagens increased at days 10 and 24 (Extended Data Fig. 3b). Fibrillar collagen transcription declined even as PSR-stained collagen area in the fibrotic region continued to increase through day 24 (Extended Data Fig. 2c), indicating ongoing protein-level accumulation after peak synthesis. The resolution markers *BMP7* and *PPARG* were also upregulated by day 24 (Fig. 5f; Extended Data Fig. 4d), suggesting that attenuation of pro-fibrotic signaling is actively regulated. Together, these data indicate that F.F. EHTs recapitulate the three phases of focal fibrosis in vivo: inflammatory and pro-fibrotic activation at day 0, proliferative remodeling at day 10 and maturation by day 24, with pro-fibrotic signaling restrained as collagen continues to accumulate.

This initial inflammatory signaling cascade was also confirmed through analysis of the inflammatory cytokines secreted into the media during EHT culture^10,48^. Inflammatory cytokine levels in both Control and F.F. EHTs were highest early in culture and declined by day 24 (Extended Data Fig. 5a), Cytokine levels within F.F. EHTs were higher than Control EHTs for most cytokines and timepoints, including day 24 (Extended Data Fig. 5b). Notably, IL-6 and TNF-α levels were significantly reduced in the F.F. EHT over time and IL-7 showed a significant decrease in expression on day 17 and a rise in levels by day 24 (Extended Data Fig. 5a (ii)).

### FAP Expression and Targeting within the Focal Cardiac Fibrosis EHT Model

To further assess the ability of the F.F. EHTs to capture dynamic pathological changes that occur after MI, we focused on FAP, a protease expressed in activated fibroblasts during wound healing. It has been used in recent years as a key marker to monitor the infarct region of the heart post-MI and fibrosis progression using radionucleotides. This is due to FAP being uniquely expressed within the infarct region and has a peak of expression 3-7 days post-MI, allowing its surface expression to be an in vivo visualization and assessment of cardiac fibrosis pathophysiology^29,49–52^. To assess FAP within the F.F. EHTs over time, we performed immunofluorescence staining at days 10, 17, and 24 in culture. On day 24, we observed spatial specificity with significantly greater FAP expression in the fibrotic region of F.F. EHTs compared to the remote region of the same tissues and Control EHTs (Fig. 6a, b(i)). When assessing the temporal aspect, The F.F. EHT fibrotic region also had a peak of FAP levels at day 17, while the Control EHTs and remote region had no significant changes over time (Fig. 6b ii-iv). Interestingly, this same pattern was not observed in the α-SMA expression in the EHTs. Rather, only the fibrotic had a significant increase in α-SMA over time, but there were no significant differences between all three regions on day 24 (Supplemental Fig. 8). Both the F.F. EHTs and Control EHTs had significantly greater soluble FAP levels on day 10 compared to day 24 and there was no difference between EHTs (Extended Data Fig. 5c). This is not unexpected as there is no correlation between circulating and tissue FAP levels and no greater circulating FAP levels post-MI in vivo^53^. Importantly, this spatiotemporal FAP expression is an indicator that the F.F. EHT recapitulates dynamic and dimorphic markers that are essential to elucidating pathogenesis of focal cardiac fibrosis.

**Fig. 6:**
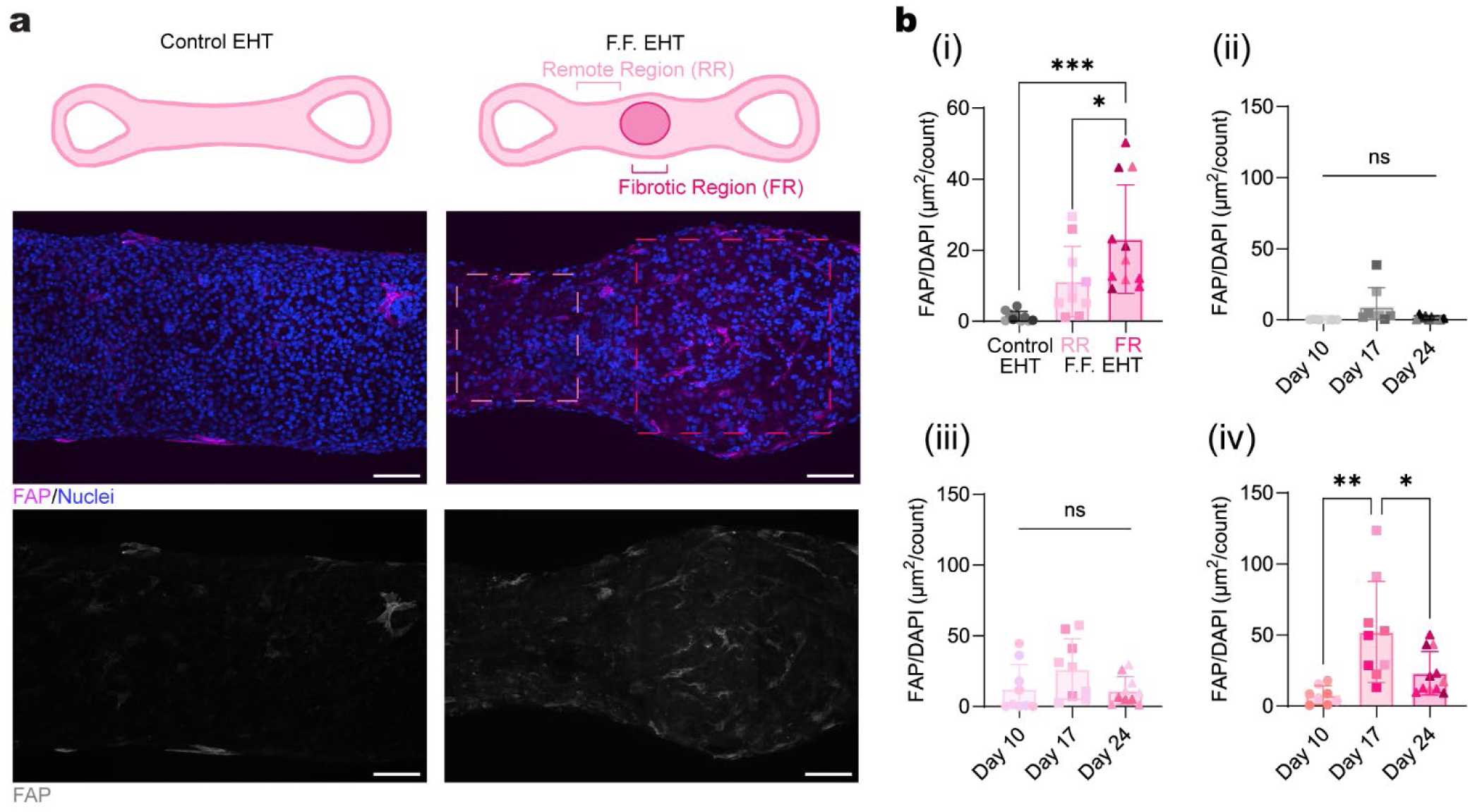
F.F. EHTs replicate the spatial and temporal FAP expression found post-MI. **a**, Schematic of Control and F.F. EHTs with the areas and representative colors of the remote region (RR) and fibrotic region (FR) demarcated (top). Representative confocal images of immunofluorescence FAP staining within Control and F.F. EHTs, with the FR and RR regions indicated by dark pink and light pink boxes, respectively (bottom). Scale bars: 100 µm**. b**, Quantification of the FAP expression normalized to nuclei count (i) between Control EHT and the RR and FR regions of the F.F. EHT and (ii) Control EHTs and (iii) RR and (iv) FR regions within F.F. EHTs over time. Data are mean ± SD, N = 3, n = 3 tissues, ns = non-significant, *p<0.05, **p<0.01, ***p<0.001, one-way ANOVA followed by Tukey’s *post hoc* test.

To expand this work with our F.F. EHTs and as proof of concept of this model being advantageous for therapeutic discovery, we administered the drug talabostat, which has been used in phase II clinical trials for enzymatic FAP inhibition^54,55^. We first tested varying concentrations and administration durations (24 hours or 3 days) of talabostat in our F.F. EHTs, delivering talabostat at the peak of FAP expression on day 17 of culture at either high (560 nM, the IC50 for FAP), medium (56 nM), or low (5.6 nM) concentrations (Extended Data Fig. 6a). LIVE/DEAD imaging showed that the addition of talabostat in all conditions did not impact cell viability (Extended Data Fig. 6b, d). Based on improved contraction compared to other doses, the medium concentration of talabostat dosed for 24 hours showed the most therapeutic potential within the F.F. EHT model and was selected for further analysis (Extended Data Fig. 6c, e).

All tissues were dosed on day 17 for 24 hours and then assessed at day 24 (Fig. 7a, b). PSR staining showed clear changes to collagen organization in the F.F. EHT with talabostat condition compared to Control and F.F. EHTs, with a less distinct fibrotic region and a more uniform fluorescent intensity than untreated F.F. EHTs (Fig. 7c, d). Quantification of the different regions shows that the addition of talabostat significantly decreases the collagen percent area in the fibrotic regions, but not the remote regions (Fig. 7e). The treated F.F. EHTs had significantly reduced tissue stiffness in both the fibrotic and remote regions compared to the untreated F.F. EHTs (7.9 ± 3.5 kPa and 5.2 ± 1.8 kPa, respectively) that were near those of Control EHT values of 4.2 ± 1.7 kPa (Fig. 7f and Supplemental Fig. 9). Further, the addition of talabostat restored F.F. EHT contractility and calcium handling back to Control EHT levels, as indicated by contraction amplitude, force, calcium amplitude, and contraction speed (Fig. 7g and Supplemental Video 2). This indicates that our F.F. EHT recapitulates the FAP inhibitor therapeutic response of decreased cardiac fibrosis and improved cardiac function that has only been observed thus far in animal models^32,56,57^.

**Fig. 7:**
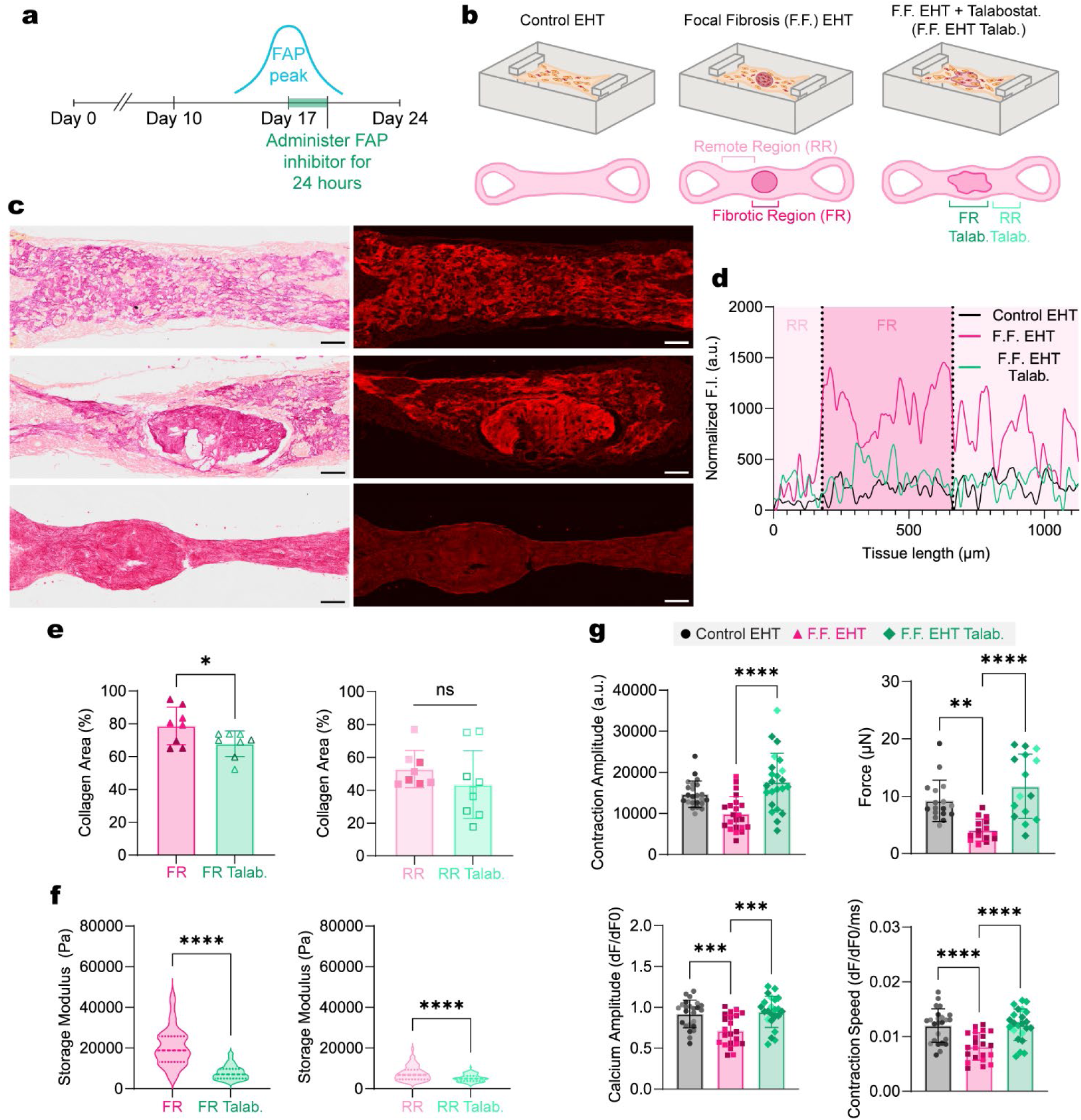
FAP inhibitor improves EHT stiffness, functionality, and calcium handling. **a**, Diagram of the dosing timeline for FAP inhibitor, talabostat, to F.F. EHTs. **b**, Schematic of Control EHT, F.F. EHT, and F.F. EHT with talabostat treatment (F.F. EHT Talab.) with the areas and representative colors of the remote region (RR) and fibrotic region (FR) demarcated. **c**, Representative PSR images of the Control EHT (top), F.F. EHT (center), and F.F. EHT Talab. (bottom) under brightfield (left) and Texas Red (right) channels. Scale bars: 100 µm. **d**, Mapping of PSR fluorescent intensity across EHT length. **e**, Quantification of collagen percent area from PSR Texas Red images for the FR and RR. **f**, Quantification of tissue stiffness through storage modulus from AFM measurement. **g**, Quantification of brightfield contractility (top) and calcium handling through calcium fluorescent intensity (bottom). Data are mean ± SD, N = 3, n ≥ 3 tissues, ns = non-significant, *p<0.05, **p<0.01, ***p<0.001, ****p<0.0001, Welch’s t-test with two-tailed criteria (e, f) and one-way ANOVA followed by Tukey’s *post hoc* test (g).

To better understand how the addition of talabostat reduced the fibrotic expression in the F.F. EHTs, we conducted bulk RNA sequencing on F.F. EHTs with and without the addition of talabostat at the final day 24 timepoint. Interestingly, there was no significance in differentially expressed genes between conditions (Extended Data Fig. 7). However, with the addition of talabostat to the F.F. EHTs, the levels of measured cytokines (IL-6, IL-8, IL-1β, IL-7, and TNF-α) and soluble FAP levels dropped to or below the Control EHT levels (Extended Data Fig. 8), meaning that the inhibition of FAP altered the inflammatory pathways as seen in vivo^31,58^.

## Discussion

Despite approximately 735,000 Americans experiencing MI every year^59^, there are currently no FDA-approved therapeutics to directly treat the focal fibrosis that occurs after MI. Therefore, there is an urgent need to better understand focal cardiac fibrosis to enable development of therapeutics to address fibrotic progression. In vitro platforms have always been an advantageous method of elucidating pathophysiological pathways^60^, but with the new push from the National Institutes of Health (NIH) on New Approach Methodologies (NAMs) and the FDA Modernization Act 2.0^61,62^, it has become essential to conduct biological research utilizing in vitro platforms. Notably, it is important when designing new in vitro model systems to maintain simplicity in fabrication to allow for high-throughput studies and easy adoption across laboratories and pharmaceutical companies. With this in mind, we developed a simple and accessible platform of an in vitro focal cardiac fibrosis microtissue model utilizing 3D printing that has a low startup cost (less than $1000) startup cost, high throughput capabilities, high efficiency, and the ability to be adaptable on every level from the hydrogel mold itself to the tissue being generated^33^.

The developed F.F. EHT platform is innovative in its recapitulation of focal cardiac fibrosis across essential disease outcomes of dimorphic and dynamic collagen deposition, significantly increased tissue mechanics, and fibrosis-specific surface bound markers rather than a primary focus on electrophysiological handling. The 5-fold increase in tissue stiffness solely within the fibrotic region is the first focal fibrosis EHT to recapitulate the dramatic mechanical difference between the infarct and remote myocardium that is observed in vivo post-MI^63^. The temporal differences in POSTN and ACTA2 gene increases and the spatiotemporal changes in FAP surface expression across the F.F. EHTs indicate progression of the fibroblast population through pathogenesis and as well as not limiting the assessment to α-SMA+ cells. One limitation that should be noted is that bulk RNA sequencing of the F.F. EHTs is a whole tissue analysis and as such we were unable to draw any specific conclusions about the behavior of the fibroblasts spatially within the F.F. EHTs. Future work could delve into further understanding of the specific fibroblast population changes over time through spatial transcriptomics techniques.

The application of F.F. EHTs to assess and therapeutically target FAP is a novel application of focal fibrosis models and EHTs in general. There have been a number of clinical trials that target FAP inhibition to reduce fibrosis, including for cancer treatment with effective results^64–67^. More recently, FAP inhibitors have been used to treat MI, with FAP inhibition post-MI improving cardiac function and reducing cardiac fibrosis levels in rodent models^32,56,57^. However, animal model data is limited and does not clarify the effect of FAP on cardiac function and fibrosis, indicating the need for in vitro models that can be used to probe these questions. In this paper we showed that our F.F. model successfully replicates the in vivo spatial and temporal expression of FAP that, to the best of our knowledge, has never been observed or studied in an EHT system previously. We were also able to begin elucidating the effect of inhibiting FAP activity on cardiac function and cytokine induction. While we observed significant improvements in cardiac function and a significant decrease in tissue stiffness and remodeling of fibular collagen with FAP inhibition, there were limited changes in gene expression with treatment indicating that the therapeutic response is not being initiated on the transcriptomic level. The soluble FAP released into media was also a direct index of the FAP activity, with soluble FAP levels and proinflammatory cytokines dropping to and below Control EHT levels, respectively, with inhibitor treatment.

To interpret these finding, it is important to note that talabostat is not solely an FAP inhibitor but also acts on dipeptidyl peptidases (DPPs)^68^. We did not focus on this aspect as DPPs in cardiac fibrosis are typically glucose/glucagon associated disease settings, such as diabetes, and myocarditis^69,70^. Future work using this F.F. EHT model could assess a variety of therapeutics including FAP and DPP specific inhibitors to deconvolute the therapeutic mechanism of action. The F.F. EHT model could also be used to delve into immune cell-fibroblast interactions by introducing immune cells, such as macrophages, into the model. This would be useful to probe questions related to the interplay between fibroblasts and immune cells in focal fibrosis, assessing how FAP and its inhibition alter the inflammatory response, and whether other FAP inhibitors further improve the cytokine response.

Beyond the work shown here, the model could be applied across various types of cardiac fibrosis, including ischemic heart disease (HFrEF) and, particularly, hypertensive heart disease (HFpEF) where tissue stiffness is essential to pathogenesis^71,72^. An advantage to our platform is the ability to emulate tissue stiffness changes in disease and show that decreases in tissue stiffness are possible with therapeutic treatment even after collagen deposition has occurred. Additionally, fibrosis is not a disease but rather an outcome of dysregulated wound healing that is defined by excessive ECM accumulation and impacted by the mechanical forces generated^73,74^. Therefore, fibrosis occurs in a variety of contexts across organ systems, and in many cases such as pulmonary fibrosis, uterine fibroids, and keloids, it presents as a spatially distinct scar tissue^75–78^. Our model system is applicable for studying ECM accumulation, tissue stiffness, and fibrotic specific markers that occur in fibrosis both spatially and homogenously across these various tissue types. Further, the ability to create a functional tissue with spatially distinct cell populations that retain their location and express differential behavior and markers within the same tissue could be utilized in a multitude of organ systems and disease states.

Overall, we have successfully created an in vitro platform that recapitulates the dynamic and dimorphic structure of focal cardiac fibrosis that occurs after MI. Our F.F. EHT model can be used to elucidate pathophysiological development of cardiac fibrosis, the role of FAP in cardiac fibrosis pathogenesis, and how FAP inhibition attenuates cardiac disfunction. It also has the potential to act as a high-throughput system for identifying new therapeutic markers and targeting pathways toward the directed reduction of cardiac fibrosis.

## Methods

### Preparation and mechanical characterization of DLP printed hydrogel molds

All materials were received from Sigma-Aldrich unless stated otherwise. The poly(ethylene glycol) diacrylate (PEGDA) hydrogel molds were DLP printed using the same protocol previously established by our lab^33^. Briefly, the photocrosslinkable hydrogel resin consisted of PEGDA (molecular weight = 700 Da, 10 vol %), lithium phenyl-2,4,6-trimethylbenzoylphosphinate (LAP) (0.5 wt%), tartrazine (2 mM), and Dulbecco’s phosphate buffered saline (DPBS, Gibco) as the macromer, photoinitiator, photoabsorber, and solvent, respectively. The PEGDA resin was deposited into the PDMS vat of a Lumen Alpha DLP printer (35 µm xy pixel resolution, Volumetric, USA) and the resin was crosslinked layer-by-layer onto the build plate with light exposure (20 mW cm^-2^, 7.5 seconds, and 100 µm layer thickness) following a computer-aided design (CAD) model designed in Fusion 360 (Autodesk, USA). The hydrogel molds were then removed from the build plate, washed in DPBS for at least 24 hours to remove unreacted resin, and sterilized by soaking in 70% ethanol for 1 hour, rinsing with sterile DPBS for 30 minutes, and exposing to an ultra-violet (UV) germicidal lamp for 1 hour. The molds were then stored in DPBS + 1% penicillin-streptomycin (P/S, Gibco) at 37°C until the day of seeding, when they were washed again with sterile DPBS and exposed to 1 hour of UV germicidal lamp to ensure sterilization.

Mechanical properties of the hydrogels were measured based on previously published methods^33^. All samples were swollen in DPBS overnight and the moduli was measured in TA Instrument Analysis software. Briefly, unconfined compression testing (Q800 DMA, TA Instruments, force ramp = 0.5 N min^-1^) was performed on DLP printed hydrogel discs (5-mm diameter, 1.5 mm thickness) and the Young’s modulus was determined by the linear elastic region of the stress-strain curve. Rectangular 3D printed hydrogels (15 x 5 x 1.5 mm^3^) underwent uniaxial tensile testing until failure (RSA-G2 DMA, TA Instruments, stretch rate = 0.05 s^-1^) to determine the tensile modulus through slope (5% to 15%) on the stress-strain curve.

To calculate the stiffness coefficient (*k*) of the flexible hydrogel pillars, we used equation (1)^79^

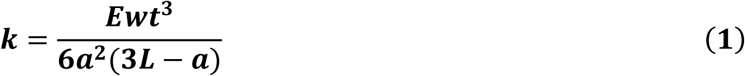

with the variables Young’s modulus of the printed hydrogel *E* (measured to be 35.4 ± 4.8 kPa; Supplemental Fig. 1), width *w* (0.5 mm) and thickness *t* (0.5 mm) of the pillar, length from the bottom of the pillar to the centroid of the cap *a* (0.85 mm), and total pillar length *L* (1 mm).

### iPSC-CM differentiation and primary HCF culture

All media and reagents for cell culture were received from Gibco unless stated otherwise. The WTC11 iPSC cell line (GM25256, Coriell Institute) was cultured in mTeSR Plus media (STEMCELL Technologies) on 10 cm plates coated in Geltrex basement membrane matrix (LDEV-free and growth factor reduced) until ∼70% confluency. The iPSCs were then passaged onto Geltrex-coated 12-well plates. Upon reaching ∼70-90% confluency, the differentiation protocol, adapted from a previously published protocol^80^, was initiated by adding the Wnt activator Chiron 99021 (Caymen) at 5 µM for 48 hours. For differentiation days 0-6, the base media of RPMI 1640 was supplemented with 1x B-27 Minus Insulin. On day 2, the cells were washed with DPBS and treated with 2 µM Wnt inhibitor C59 (SelleckChem) for 48 hours. On day 4, the cells were washed with DPBS and left to recover in base media for 48 hours. On day 6, the media was fully changed to maintenance cardiomyocyte media (CM media), consisting of RPMI 1640 supplemented with 1x B-27 (Gibco) and 1% P/S. Cells received a half media change of CM media every other day until lifting for EHT seeding between day 12 and day 15.

Primary left ventricular human cardiac fibroblasts (HCFs, male, PromoCell) were cultured in T75 flasks and low activation fibroblast media (MCDB 131, 10% heat-inactivated fetal bovine serum (FBS), 1% P/S, 1 ng mL^-1^ human bFGF, 5 µg mL^-1^ human insulin (Santa Cruz Biotech)) until 80% confluent. The media was changed every 2 days, and all cells used were below passage 7. Low activation of fibroblasts was confirmed by comparing the number of α-SMA+ cells between HCFs grown in low activation media to a positive control of HCFs activated with 2 ng mL^-1^ TGFβ and IL-1β for 72 hours.

### Flow cytometry

Differentiated iPSC-CMs were harvested on the day of EHT seeding (cell age day 12-15), resuspended at 1.5 x 10^6^ cells mL^-1^, and seeded at 250 µL per well in a 96-well U-bottom plate (Thermo Fisher Scientific). Cells were stained with LIVE/DEAD Fixable Green Dead Cell Stain 1:1000 in DPBS (Thermo Fisher Scientific, L34969) for 30 minutes, washed, and fixed in 4% paraformaldehyde (PFA) for 15 minutes. Fixed cells were then washed and stored in DPBS at 4 °C. On the day of analysis, cells were permeabilized with 0.1% Triton X-100 (Sigma) in PBS for 5 minutes, blocked in 1% bovine serum albumin (BSA, Sigma) in DPBS for 30 minutes, incubated with anti-cardiac troponin T 1:800 in 1% BSA in DPBS (Thermo Fisher Scientific, MA5-12960, clone 13-11) for 1 hour, washed, and incubated with donkey anti-mouse IgG Alexa Fluor 555 1:1000 in 1% BSA in DPBS (Thermo Fisher Scientific A32773) for 1 hour. Cells were washed, resuspended in 1000 µL DPBS, and transferred to flow cytometry tubes on ice for data acquisition. All staining, blocking, and permeabilization steps were performed at room temperature in the dark and all washes used a single addition of DPBS with centrifugation at 200 x g for 5 minutes.

Samples were acquired on a BD FACSCelesta flow cytometer, collecting 25,000 events per sample. Gating was established using unstained cells, fluorescence-minus-one controls, and fully stained samples. FCS files were analyzed in FlowJo v11.0 with the gating strategy shown in Supplemental Figure 2. Data are from three independent differentiation runs.

### Fabrication and treatment of EHTs

Between differentiation days 12-15, the iPSC-CMs were harvested using trypsin-EDTA (0.25%, Gibco) at 37°C for 7 minutes. Recovery media consisting of 80% cardiomyocyte media (RPMI 1640 base media, 1x B-27, 1% P/S), 20% FBS, and 5 µM ROCK inhibitor (Y-27632, SelleckChem) was added to the cells to neutralize the trypsin. The HCFs were harvested using Accutase (STEMCELL Technologies) at 37°C for 7 minutes and neutralized with HCF media. Both cell populations were dissociated into a single cell suspension, mixed into the desired 9:1 (EHT) or 1:9 (fibrotic spheroid) iPSC-CM:HCF ratio, pelleted via centrifugation (220 x g for 5 minutes), and resuspended in recovery media. The sterilized hydrogel molds were moved into well-plates and aspirated to remove all liquid from inside the wells of the mold. The ECM component of the EHT was prepared by mixing type I bovine collagen solution (TeloCol-10, Advanced BioMatrix) with prechilled sterile DPBS to achieve a concentration of 1 mg mL^-1^ collagen. This solution was supplemented with 10% Geltrex, neutralized to pH 7 with 0.1 N NaOH (Sigma), and mixed with the cell suspension to achieve final cell concentrations of 10 million cells mL^-1^ for EHTs or 1.67 million cells mL^-1^ for the fibrotic spheroids. For Control EHTs, 5.5 µL of cell-laden collagen solution was seeded into each well of the micropillar hydrogel molds and crosslinked for 30 minutes at 37°C. After crosslinking, the molds were immersed in recovery media for 48 hours and then switched to CM media with media changes every other day for the duration of culture. The day of EHT formation was defined as day 0 and EHTs were cultured for up to 24 days.

To create fibrotic spheroids, 3 µL of cell-laden collagen solution (1:9 iPSC-CMs:HCFs, 1.67 million cells mL^-1^, i.e. 5000 cells per spheroid) was seeded into a U-shaped bottom 96-well plate, centrifuged at 200 x g for 40 seconds, and crosslinked for 30 minutes at 37°C. After incubation, 150 µL of HCF media was added to each well and the spheroids were spun down at 100 x g for 40 seconds. The spheroids were cultured for 48 hours prior to being used in F.F. EHTs.

To seed F.F. EHTs, 3 µL of cell-laden collagen solution (9:1 iPSC-CMs:HCFs, 10 million cells mL^-1^) was added to the wells of each hydrogel micropillar mold and crosslinked for 15 minutes. After incubation, the media supernatant of the fibrotic spheroid was carefully aspirated to ensure removal of all liquid. 2 µL of cell-laden collagen solution was then pipetted (P10 pipette with a widened pipette tip) on top of each fibrotic spheroid within the 96-well and the 2 µL solution with spheroid encapsulated in the gel was then pipetted back up and added into the center of the EHT well between the 2 micropillars. The EHTs were then thermally crosslinked at 37°C for 30 minutes. The total cell count for F.F. EHTs consisting of 5 µL of cell-laden solution plus the fibrotic spheroid matches the total cell count of Control EHTs. After crosslinking incubation, the molds were immersed in recovery media for 48 hours, then switched to CM media with media changes every other day for the duration of culture.

For FAP inhibitor treatment of F.F. EHTs, talabostat (Caymen) was reconstituted at 560 µM in sterile DPBS. On day 17 of EHT culture, talabostat was added to CM media to achieve final concentrations of 560 nM, 56 nM, and 5.6 nM for high, medium, and low doses respectively, and added to the F.F. EHTs. After either 24 hours or 3 days, the media containing talabostat was aspirated, EHTs were washed with DPBS, and CM media was added every other day until the final timepoint of day 24.

### Contractility and calcium handling of EHTs

On day 24 of culture, the EHTs were treated with intracellular calcium indicator dye (Cal-520, AAT Bioquest, 4 µM) and Pluronic Acid (0.04%) in Tyrode’s Salts (Thermo) for 90 minutes at 37°C. The dye was then washed and replaced with fresh Tyrode’s Salts. For all contractility and calcium handling measurements, the EHTs were electrically stimulated at 1 Hz frequency and 22 V using IonOptix electrodes with Myopacer pacing setup in a glass bottomed 6-well plate. Videos were captured on a Nikon Ti2 Eclipse with AXR scanning confocal microscope (2x objective, 66 Hz frame rate). The brightfield contraction recordings were analyzed through an open-source software, Muscle-Motion^81^, to determine the contraction amplitude and contraction duration. The force of contraction was calculated through the distance of deflection of the micropillars during contraction and the micropillar stiffness coefficient^79^. The intracellular calcium dye recordings were analyzed to acquire the calcium handling of the EHT using an open-source software, BeatProfiler^82^, with the outputs of calcium amplitude, contraction speed, and full width half max (FWHM) of the calcium transient.

### Immunofluorescence staining

Cell viability was assessed using the LIVE/DEAD viability/cytotoxicity kit (Invitrogen, L3324). Unfixed samples were incubated with calcein AM (2 uM, live cells) and ethidium homodimer-1 (4 uM, dead cells) in PBS for 30 minutes at room temperature.

Samples were fixed with 4% PFA for 15 minutes, permeabilized with 0.1% Triton X-100 for 10 minutes, and blocked with 5% BSA for 30 minutes. All BSA solutions were prepared in DPBS. Samples were then incubated overnight at 4°C with primary antibodies in 3% BSA: mouse anti-cardiac troponin T (Invitrogen, MA5-12960, 1:200), mouse anti-α-actinin (Invitrogen, MA1-22863, 1:200), rabbit anti-α-smooth muscle actin (Abcam, ab124964, 1:200), rabbit anti-vimentin (Invitrogen, MA5-16409, 1:200), sheep anti-fibroblast activation protein (R&D Systems, AF3715, 1:100), and rat anti-Ki-67 (eBioscience, 14-5698-80, 1:500). After two brief rinses and three 5 minutes washes in 3% BSA, samples were incubated for 1 hour at room temperature with secondary antibodies diluted 1:1000 in 3% BSA: donkey anti-mouse Alexa Fluor Plus 488 (Invitrogen, A32766), donkey anti-rabbit Alexa Fluor Plus 555 (Invitrogen, A32794), donkey anti-sheep Alexa Fluor 647 (Invitrogen, A-21448), and goat anti-rat Alexa Fluor 568 (Invitrogen, A-11077). F-actin was labelled with Alexa Fluor 647-phalloidin (Invitrogen, A22287, 1:250) for 1 hour at room temperature together with secondary antibodies, and nuclei were counterstained with Hoechst 33342 (Thermo Fisher Scientific, 1:1000). Samples were rinsed twice and washed three times for 5 minutes in PBS before confocal imaging.

Fluorescence images were quantified using ImageJ v.1.54p and MATLAB R2025a. For each image, three z-stack slices acquired at comparable depths within the tissue or well were combined into a sum-of-slices projection. Nuclei were counted in the Hoechst channel using custom MATLAB code. For each marker, the fluorescence signal was thresholded in ImageJ using a fixed threshold applied uniformly across all conditions, and the positive area was quantified and normalized to the nuclei count of the same image. Values from two to three images were averaged to give one measurement per sample.

### Histology

EHTs fixed in 4% PFA were embedded in small (∼1 cm x 0.5 cm x 0.1 cm) blocks of 1 wt% agarose prior to paraffin embedding. Sections (7 µm) were cut on a manual microtome, deparaffinized in Citrisolv, and rehydrated through a graded ethanol series (100%, 95%, 70%, 50%) into distilled water. Sections were stained with Picrosirius Red for 25 minutes, washed in 0.5% acetic acid for 5 minutes, dehydrated in a graded ethanol series, cleared in Citrisolv, and mounted with Permount mounting medium.

Slides were imaged on an Evident VS200 slide scanner with a 10x objective in the brightfield and Texas Red channels to capture PSR appearance and autofluorescence respectively; images were analyzed in ImageJ 1.54p. The pillar regions of each EHT were cropped out to minimize confounding boundary effects, and the resulting tissue boundaries were automatically detected using Analyze Particles. A region of interest was then manually drawn around the focal fibrotic region within applicable sections, and the collagen-positive area was quantified in the Texas Red channel through fixed intensity thresholding. Collagen percent area was calculated as the area of PSR fluorescent signal above a certain threshold divided by the total tissue area. Whole tissue values for F.F. EHTs were calculated as an area-weighted average of values from remote and F.F. regions. Values from at least 3 sections per EHT were averaged to yield a single value per tissue.

### Atomic force microscopy

Atomic force microscopy (AFM) microrheology measurements were performed using a Bruker NanoWizard V instrument. EHT samples were prepared by flash freezing and embedding in OCT and then cryosectioning into 30 µm sections onto positively charged glass slides. All measurements were performed submerged in PBS prior to and during data acquisition. Force spectroscopy measurements were carried out using SAA-SPH-1UM cantilevers (nominal spring constant ∼0.15 N m^-1^). Regions of fibrosis were located using the AFM’s integrated brightfield microscope. Microrheology curves were acquired at a frequency of 1 Hz, with a normal force of 1 nN, approach distance of 10 µm, and approach velocity of 2 µm s^-1^. For each sample, measurements were collected over a 5 × 5 grid spanning an area of 25 × 25 µm. A total of three biological replicates (independently differentiated samples) were analyzed, with 3 EHTs per biological replicate. Curves were processed using the Bruker Data Processing software, with poorly fitted curves filtered out.

### RNA extraction

20 EHTs per technical replicate were harvested from the hydrogel molds at the desired timepoint and frozen at -80°C. The EHTs were homogenized in Trizol and incubated in 1:5 chloroform for 7 minutes. After incubation, the samples were centrifuged at 12,000 x g for 5 minutes at 4°C. The supernatant was mixed with 75% ethanol and added to the column from the RNeasy Mini Kit (Qiagen). The RNA washing and elution followed the manufacturer’s protocol, and the concentration was determined via NanoDrop.

### RNA sequencing

A complete list of software and packages used, with versions, is provided in Supplemental Table 1. Bulk 3’ end RNA sequencing was performed by Plasmidsaurus on an Illumina NovaSeq X Plus. Reads were filtered and trimmed using fastp and subsequently aligned to the human reference genome GRCh38.p14 using STAR with Ensembl Release 114 annotations. Following UMI-based deduplication, gene-level quantification was performed using featureCounts and counts were annotated from the Ensembl Release 114 GTF file.

Sample quality was assessed using STAR alignment statistics, per-read GC content distributions, principal component analysis (PCA), and pairwise Spearman’s rank correlations. Mapping rate was calculated as the percentage of input reads aligned to the reference genome. Day 24 tissue group 3 (TG3) had a mapping rate of 57.64%, compared with 97.66–98.56% (mean 98.29%) for all other samples, despite having a comparable number of input reads (Supplemental Table 2). Day 24 TG3’s mapped, uniquely mapped, and multiply mapped read counts and mapping rate were all statistical outliers by ROUT test (Q = 1%). This sample had a left-shifted GC content distribution relative to all other samples, showed separation from the remaining day 24 replicates via PCA, and showed reduced Spearman’s correlations with all other samples (Supplemental Fig. 10). Day 24 TG3 was therefore excluded from all downstream analyses, leaving five untreated replicates at day 24.

Differential expression analysis was performed on raw gene counts using DESeq2. Two analyses were conducted: a time course comparing untreated samples across days 0, 10, and 24, and a separate comparison of talabostat-treated and untreated samples at day 24. Genes with false discovery rate (FDR) <u>≤</u> 0.05 and log_2_(FC) ≥ 1 were considered significantly differentially expressed.

For the time-course analysis, genes with fewer than 10 counts in more than 8 samples were removed prior to analysis to mitigate noise. Time-dependent expression changes were identified using a likelihood ratio test, and Wald tests were subsequently applied for pairwise comparisons. The top 30 differentially expressed genes (DEGs) were selected by filtering to significant genes and ranking by the maximum absolute log_2_(FC) across the three contrasts, excluding non-coding biotypes. For the talabostat comparison, genes with fewer than 10 counts in more than 5 samples were removed, and comparison statistics were obtained by Wald test.

Gene set enrichment analysis (GSEA) was performed using clusterProfiler against the MSigDB Hallmark collection with gene sets restricted to 15-500 genes and ranked by Wald test statistic. Pathways with FDR <u>≤</u> 0.05 were considered significantly enriched, and the top 10 by absolute normalized enrichment score were visualized.

Gene-level expression values were reported as DESeq2 normalized counts. For heatmaps and per-gene trajectory plots, z-scores were calculated from variance-stabilized counts, with expression averaged across replicates within each group prior to scaling. For selected gene sets, core enrichment genes shared by at least two time-point comparisons were visualized as z-score trajectories, with each line representing a single gene.

### Multiplex cytokine analysis

Conditioned media samples collected on EHT days 10, 17, and 24 were tested using a multiplex panel from Millipore Sigma (Milliplex Human High Sensitivity T-Cell Magnetic bead panel, HSTCMAG28SPMX13) following the manufacturer protocol. The test included a standard curve and positive and negative controls provided in the kit. All conditioned media samples were tested neat and in duplicate. Tests were read on a BioRad BioPlex 200 and results were computed using the standard curve.

### ELISA for FAP

Conditioned media samples collected on EHT days 10, 17, and 24 were tested using a Human FAP SimpleStep ELISA kit (Abcam, cat #ab256404) following the manufacturer protocol. All conditioned media samples were tested neat and in duplicate. Tests were read on a SpectraMax MC (Molecular Devices) and results were computed using the standard curve included within the test kit.

### Statistical Analysis

All statistical analyses were performed in GraphPad Prism 11 apart from differential gene expression analysis and gene set enrichment analysis, which were performed as noted in the RNA Sequencing methods section. Data are presented as mean ± SD with N (biological replicates) and n (technical replicates) ≥ 3 unless otherwise specified. All measurements were taken from distincComparisons of two groups were performed using an unpaired Welch’s t test. Comparisons of three or more groups with one categorical variable were performed using a one-way analysis of variance (ANOVA). Comparisons of four or more groups with two categorical variables were performed using a two-way ANOVA. If significant effects were identified via ANOVA, Tukey’s post-hoc multiple comparisons test was used to identify pairwise statistics. Outliers were identified for exclusion using a ROUT outlier test with Q = 1%. *p* values < 0.05 were considered statistically significant (\**p* < 0.05, \*\**p* < 0.01, \*\*\**p* < 0.001, \*\*\*\**p* < 0.0001).

## Data Availability

The main data supporting the results in this study are available within the paper and its Extended and Supplementary Information. All source data for the figures will be provided with this paper and additional data is available upon request.

## Acknowledgements

M.O. and J.A.B. conceived the study. M.O. and A.M. designed and performed the experiments. M.O. and A.M. conducted general data analysis, and A.M. conducted analysis of RNA-seq data. C.A. provided experimental assistance with atomic force microscopy analysis of tissue stiffness. L.F. provided experimental assistance with enzyme-linked immunosorbent assay (ELISA) analysis of soluble factors. A.D. contributed to development of the Control EHT model. F.S., S.G., L.A.L., and J.A.B. supervised the study and secured funding. We thank the BioFrontiers Institute’s Advanced Light Microscopy Core (RRID: SCR_018302) for their contribution to the histology imaging work and the Flow Cytometry Shared Facility (FCSF) using RRID:SCR_019309 and Instrument Grant Number S10OD021601.

