## Extended and Supplemental Figures for "Modeling Focal Cardiac Fibrosis with Engineered Heart Tissues to Assess Cardiac Therapeutics"

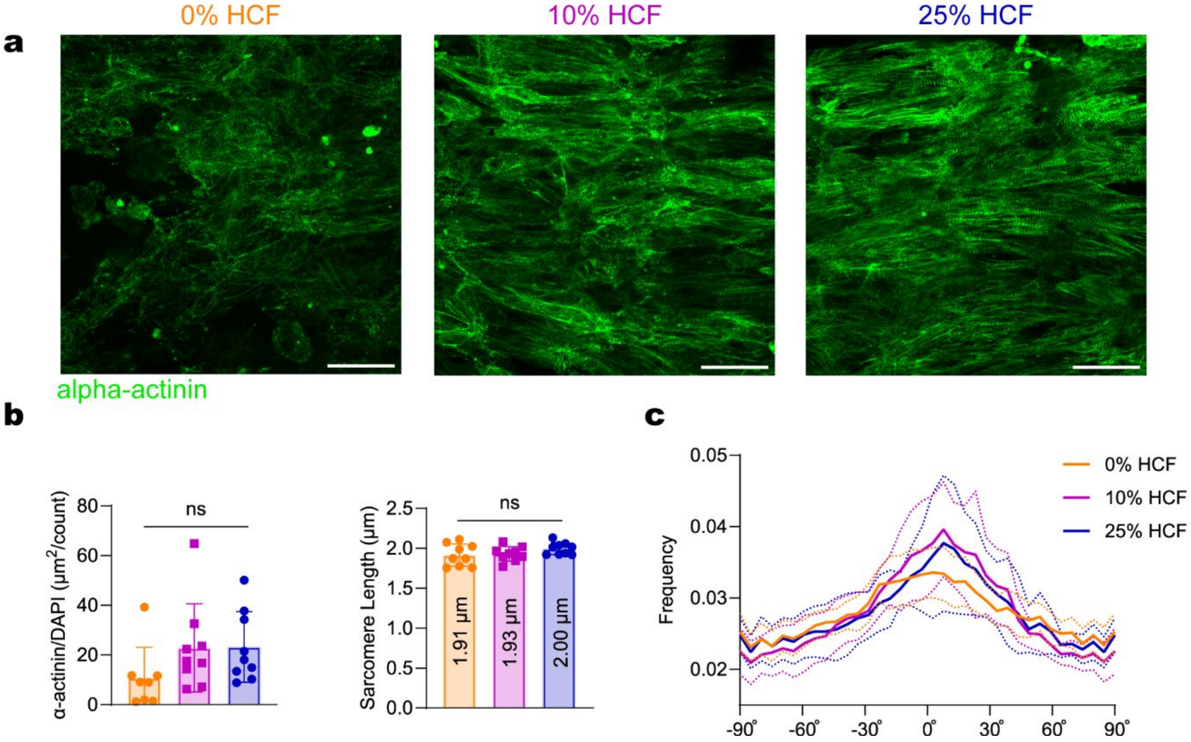


**Extended Data Fig. 1: The addition of HCFs to EHTs alters sarcomere organization. a**, Representative confocal images of cardiomyocyte sarcomeres (α-actinin; green) within EHTs on day 24, showing improved sarcomere organization with the addition of 10% or 25% HCFs. Scale bars: 50 μm. **b**, Quantification of sarcomere fluorescent intensity normalized to nuclei count (left) and sarcomere length (right). The mean sarcomere length is listed within the bars of the graph**. c**, Quantification of sarcomere alignment through frequency distribution as a function of directionality. Solid lines represent mean values and dotted lines represent the standard deviation. Data are mean ± SD, $N = 3$, $n \geq 3$ tissues, ns = non-significant, one-way ANOVA followed by Tukey’s *post hoc* test.

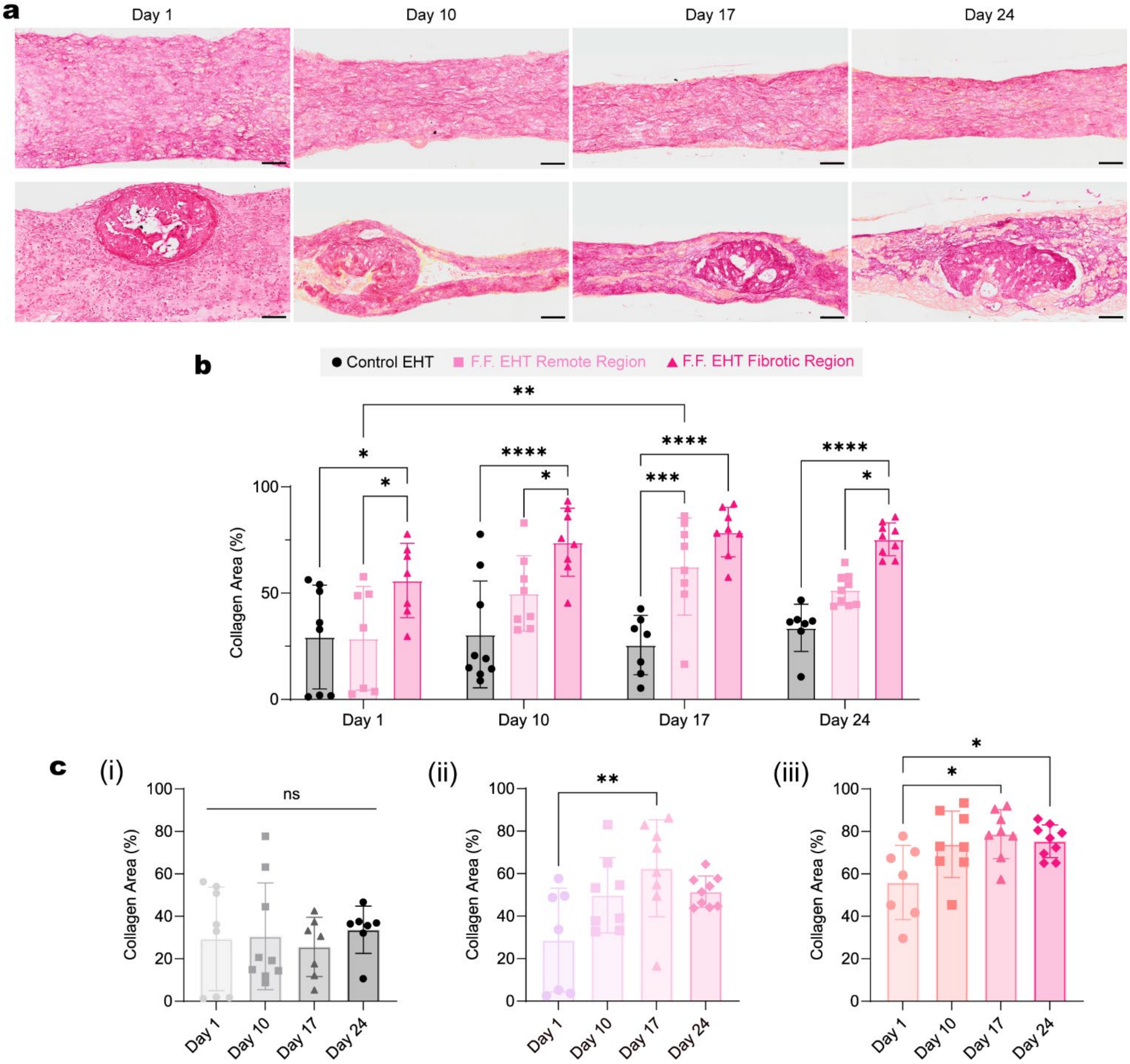


**Extended Data Fig. 2: Fibrillar collagen increases over time in the focal fibrotic region of the F.F. EHT and remains visually distinct.** **a**, Representative brightfield Picrosirius Red histology images of Control (top) and F.F. (bottom) EHTs from day 1 to day 24. Scale bars: 100 μm. **b**, Quantification of collagen percent area across Control EHTs and the remote region (RR) and fibrotic region (FR) of F.F. EHTs, showing the same relationship between regions throughout culture duration. **c**, Quantification of collagen percent area for specific regions including (i) Control EHT, (ii) RR F.F. EHT, and (iii) FR F.F. EHT as assessed via Texas Red channel. Data are mean ± SD, N = 3, n ≥ 3 tissues, ns = non-significant, $*p<0.05$, $**p<0.01$, $***p<0.001$, $****p<0.0001$, two-way ANOVA followed by Tukey’s *post hoc* test (b) and one-way ANOVA followed by Tukey’s *post hoc* test (c).

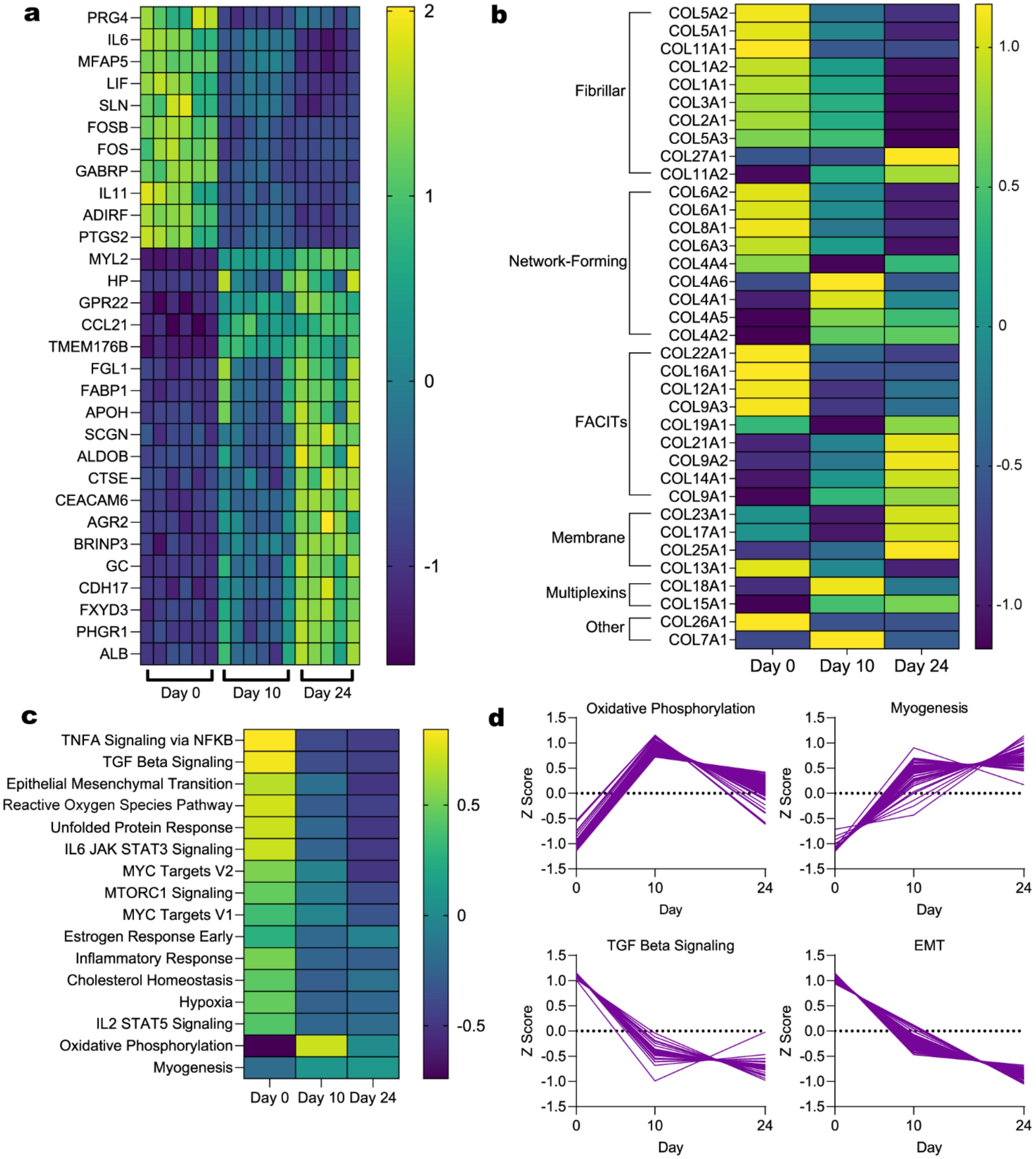


**Extended Data Fig. 3: Differential gene expression in F.F. EHTs over time.** **a,** Heat map of z-scores of variance-stabilized counts by sample of the top 30 DEGs, ranked by maximum $|\log_2 FC|$ across all pairwise timepoint comparisons. **b,** Heat map of z-scores of collagen-associated genes grouped by structural class. **c,** Heat map of all Hallmark gene sets ranking in the top 10 by |NES| (FDR ≤ 0.05) in any pairwise timepoint comparison; values are the mean z-scores from all core enrichment genes for each respective gene set. **d,** z-score trajectories calculated as in c, of core enrichment genes shared by at least two pairwise comparisons for selected Hallmark gene sets.

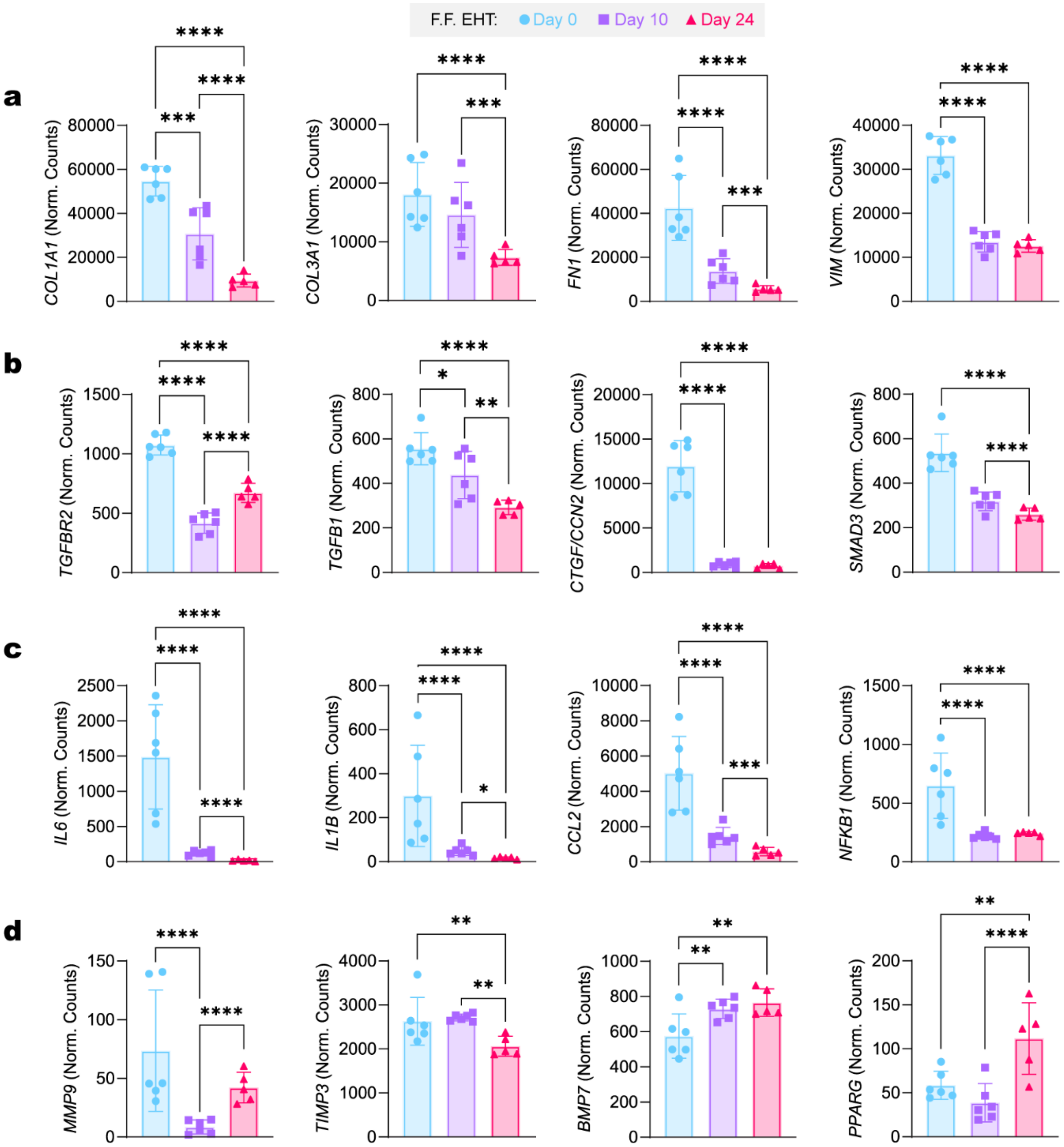


**Extended Data Fig. 4: Fibrotic gene expression changes in F.F. EHTs over time.** DESeq2-normalized counts of selected genes associated with **a**, structural ECM proteins and fibroblast identity, **b**, TGFβ signaling, **c**, inflammatory signaling, and **d**, ECM turnover and anti-fibrotic behavior at days 0, 10, and 24. Data are mean ± SD, N = 3, n = 3 with each consisting of 20 pooled tissues, *$p<0.05$, **$p<0.01$, ***$p<0.001$, ****$p<0.0001$, likelihood ratio test across all timepoints followed by pairwise Wald tests with Benjamini-Hochberg correction.

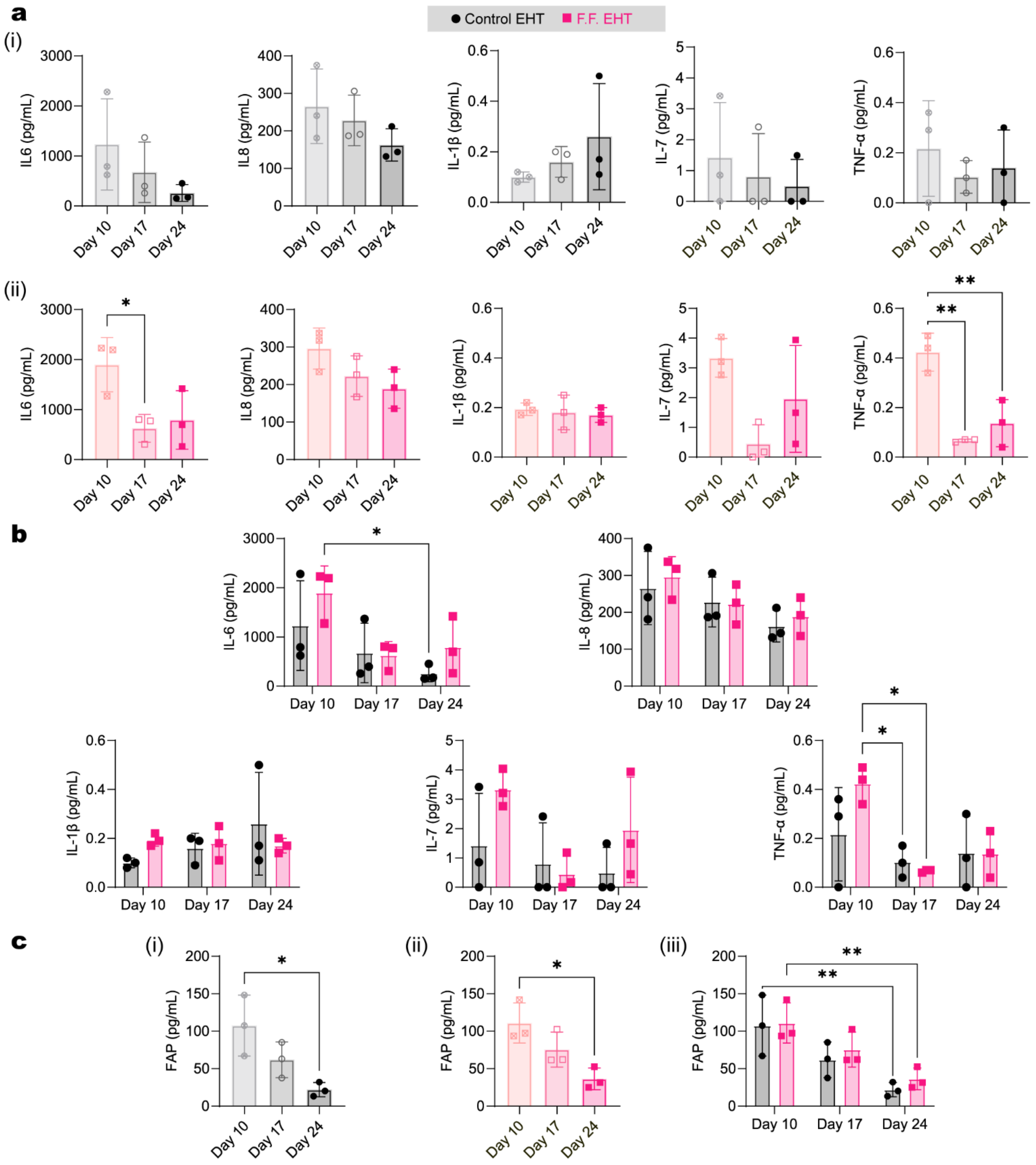



**Extended Data Fig. 5: Inflammatory cytokines and soluble FAP decrease over time. a,** Quantification of inflammatory cytokines IL-6, IL-8, IL-1β, IL-7, and TNF-α over time for (i) Control EHTs and (ii) F.F. EHTs. **b,** Comparison of inflammatory cytokines between Control EHTs (black) and F.F. EHTs (pink) over time **c,** Quantification of soluble FAP levels over time in (i) Control EHTs and (ii) F.F. EHTs. Comparison between Control and F.F. EHTs over time displayed in (iii). All cytokines and soluble FAP levels were measured from conditioned media. All data are mean ± SD, $N = 3$, $n=1$, *$p<0.05$, **$p<0.01$, **a** and **c** (i),(ii) one-way ANOVA and (iii) two-way ANOVA with both followed by Tukey’s *post hoc* test; **b** and **c** (iii) two-way ANOVA followed by Tukey’s *post hoc* test.

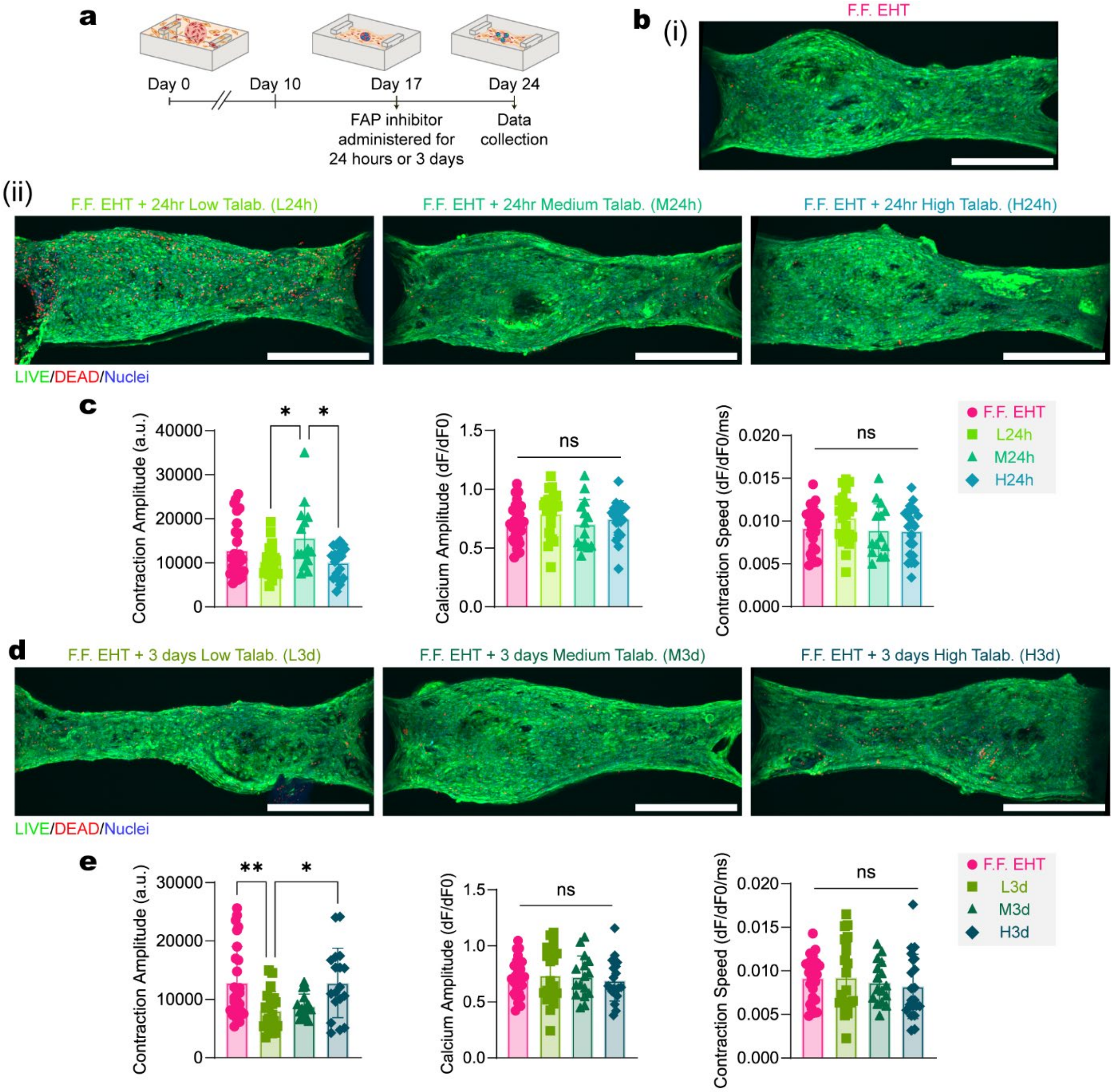


**Extended Data Fig. 6: Influence of FAP inhibitor on F.F. EHT viability, function, and calcium handing. a**, Schematic of the dosing timeline for FAP inhibitor, talabostat, administration to F.F. EHTs for either 24 hours or 3 days. **b**, Representative LIVE/DEAD imaging of (i) untreated F.F. EHTs and (ii) F.F. EHTs treated with talabostat for 24 hours with various dosing levels. Scale bars: 500 µm. **c**, Quantification of functional and calcium handling properties of F.F. EHTs dosed with 24 hours of talabostat at three concentrations compared to untreated F.F. EHTs. **d,** Representative LIVE/DEAD imaging of the F.F. EHTs treated with talabostat for 3 days with various dosing levels. Scale bars: 500 µm. **e**, Quantification of functional and calcium handling properties of F.F. EHTs dosed with 3 days of talabostat at three concentrations compared to untreated F.F. EHTs. Data are mean ± SD, $N = 3$, $n \geq 3$ tissues, ns = non-significant $*p<0.05$, $**p<0.01$, one-way ANOVA followed by Tukey’s *post hoc* test.

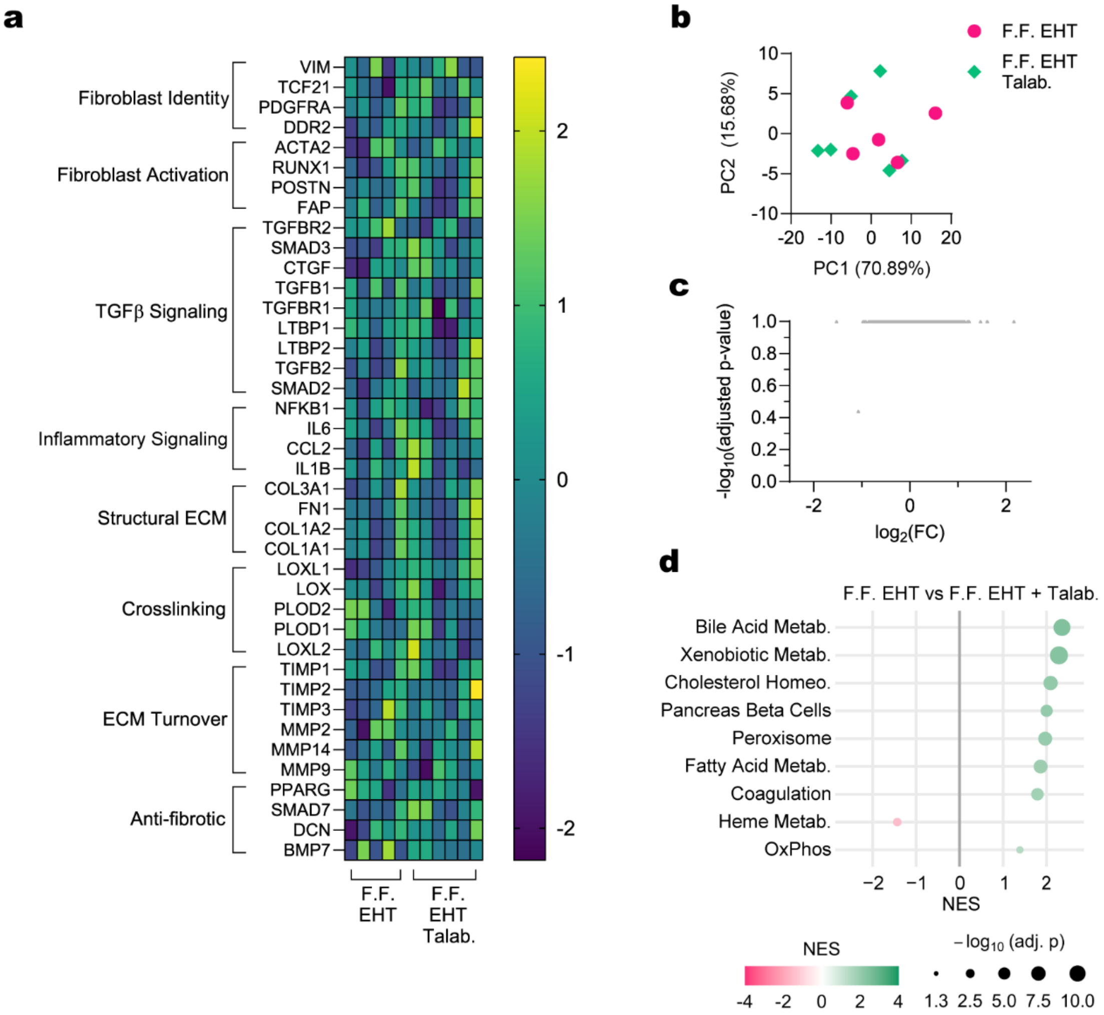



**Extended Data Fig. 7: The addition of FAP inhibitor, talabostat, has limited impact on RNA expression in F.F. EHTs. a,** Heat map of z-scores of variance stabilized counts by sample for a curated panel of fibrosis-associated genes. **b**, Principal component analysis of variance-stabilized counts. **c**, Volcano plot of differential gene expression between treated and non-treated groups, with no genes reaching significance (FDR ≤ 0.05, $|\log_2 FC| \geq 1$). **d**, Gene set enrichment analysis against MSigDB Hallmark gene sets, showing all significant gene sets (FDR ≤ 0.05). N= 3, n ≥ 2 with each consisting of 20 pooled tissues, Wald test with Benjamini-Hochberg correction.

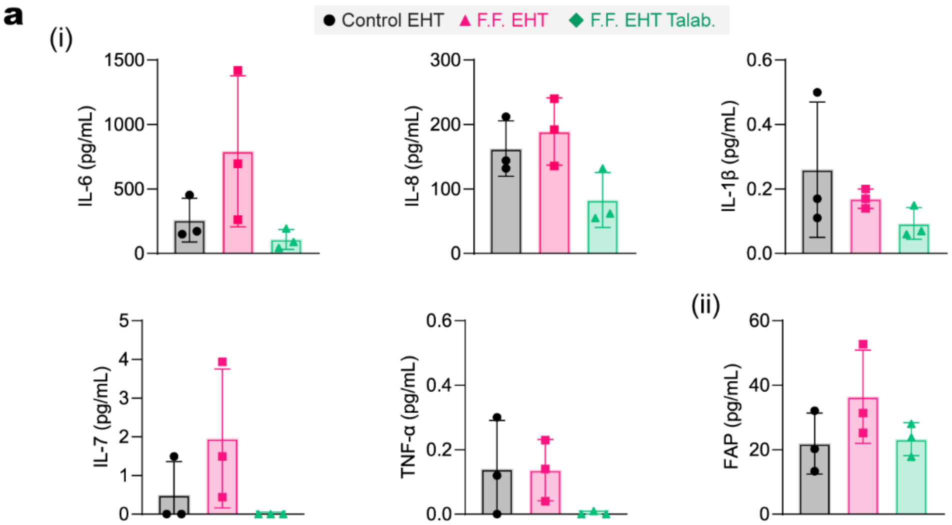


**Extended Data Fig. 8: Inflammatory cytokines are non-significantly reduced by inhibiting FAP. a,** Quantification of (i) inflammatory cytokines IL-6, IL-8, IL-1β, IL-7, and TNF-α and (ii) soluble FAP levels in conditioned media collected from Control EHTs, F.F. EHTs, and F.F. Talab. EHTs at day 24 in culture. Data are mean ± SD, $N = 3$, $n = 1$, all non-significant, one-way ANOVA followed by Tukey’s *post hoc* test.

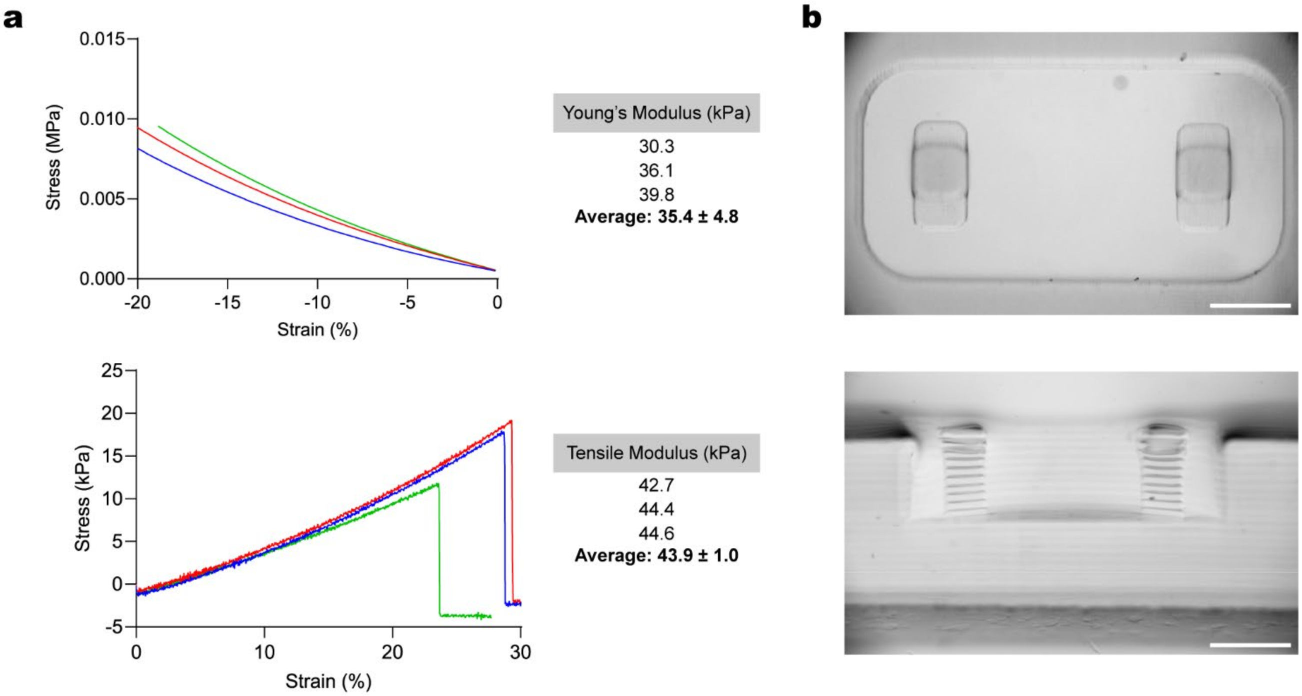


| Young's Modulus (kPa) |
| --- |
| 30.3 |
| 36.1 |
| 39.8 |
| **Average: 35.4 ± 4.8** |

| Tensile Modulus (kPa) |
| --- |
| 42.7 |
| 44.4 |
| 44.6 |
| **Average: 43.9 ± 1.0** |

**Supplemental Data Fig. 1: Mechanical properties of DLP printed hydrogel molds. a**, Compressive (top) and tensile (bottom) stress-strain curves of DLP printed PEGDA hydrogels used to determine the Young’s modulus and tensile modulus, respectively. n = 3, Data are mean ± SD **b**, Representative images of one well of the hydrogel mold for forming one EHT from the top (top) and side (bottom). Scale bars: 500 μm.

**a**

(i)

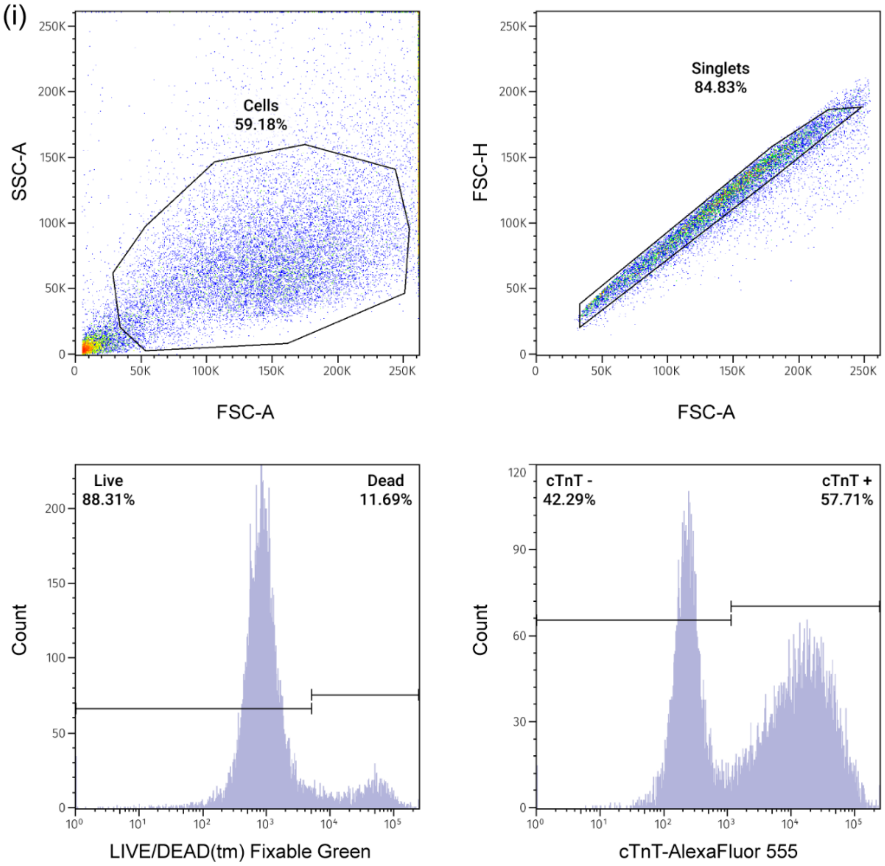


(ii)

| | Cells | Singlets | Live | cTnT+ |
| --- | --- | --- | --- | --- |
| batch 1 | 60.14% | 83.10% | 88.56% | 71.24% |
| batch 2 | 59.81% | 84.83% | 88.31% | 57.71% |
| batch 3 | 56.62% | 82.16% | 89.52% | 50.96% |
| Avg. ± SD | 58.65 ± 1.82% | 83.36 ± 1.35% | 88.80 ± 0.64% | 59.97 ± 10.33% |

**b**

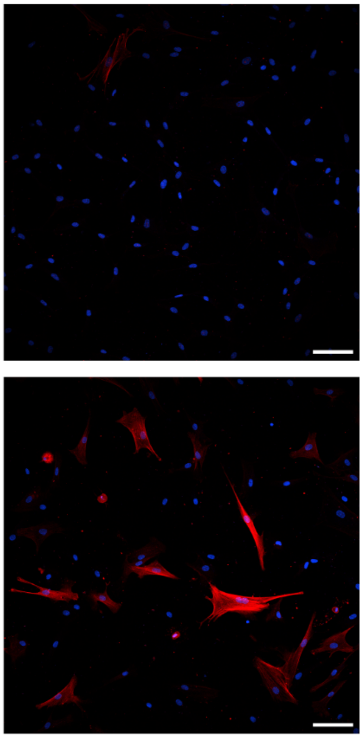

Alpha-smooth muscle actin/Nuclei

**c**

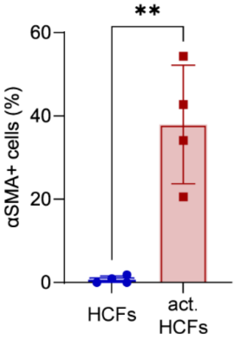


**Supplemental Data Fig. 2: Characterization of cell populations seeded into EHTs. a,** (i) Representative flow cytometry plots showing the sequential gating strategy used to quantify cardiomyocyte purity ($cTnT^+$) of iPSC-derived cells: cells (FSC-A versus SSC-A), singlets (FSC-H versus FSC-A), live cells (LIVE/DEAD Fixable Green), and $cTnT^+$ cells. There were 25,000 events per sample measured. (ii) Table showing the percentage of events within each gate (relative to the parent population) for three independent differentiations/batches (N=3). **b,** Representative images of α-smooth muscle actin (α-SMA) in quiescent (top) and activated (bottom) HCFs. Quiescent fibroblasts were used in the formation of the EHTs. Scale bars: 100 µm. **c,** Quantification of α-SMA+ cells in quiescent and activated fibroblasts cultured in 2D. Data are mean ± SD, n = 3, *$p<0.05$, **$p<0.01$, ***$p<0.001$, ****$p<0.0001$, Welch’s t-test with two-tailed criteria.

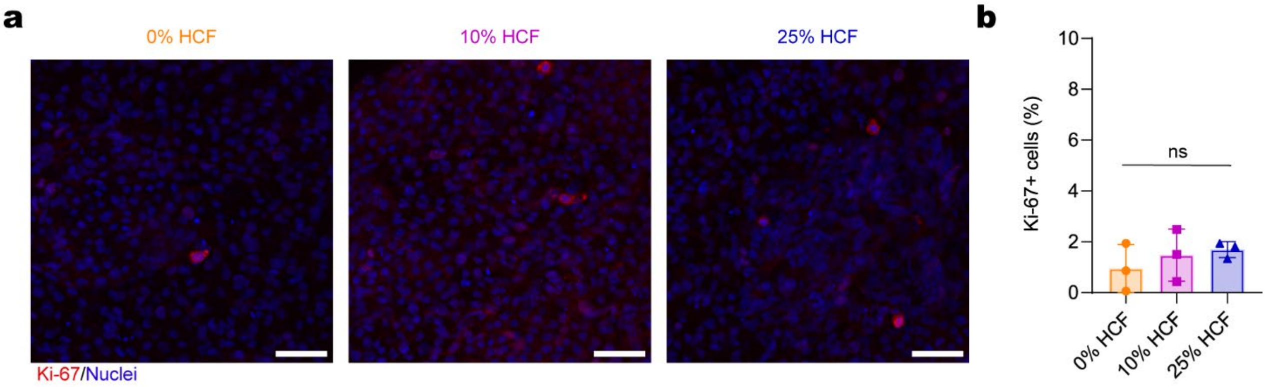


**Supplemental Data Fig. 3: The presence of HCFs does not increase proliferation in EHTs.** a, Representative images of Ki-67 (red) and nuclei (blue) stained 0%, 10% and 25% HCF EHTs. Scale bars: 50 μm. b, Quantification of Ki-67+ proliferating cells. Data are mean ± SD, $N = 1$, $n = 3$ tissues, ns = non-significant, one-way ANOVA followed by Tukey’s *post hoc* test.

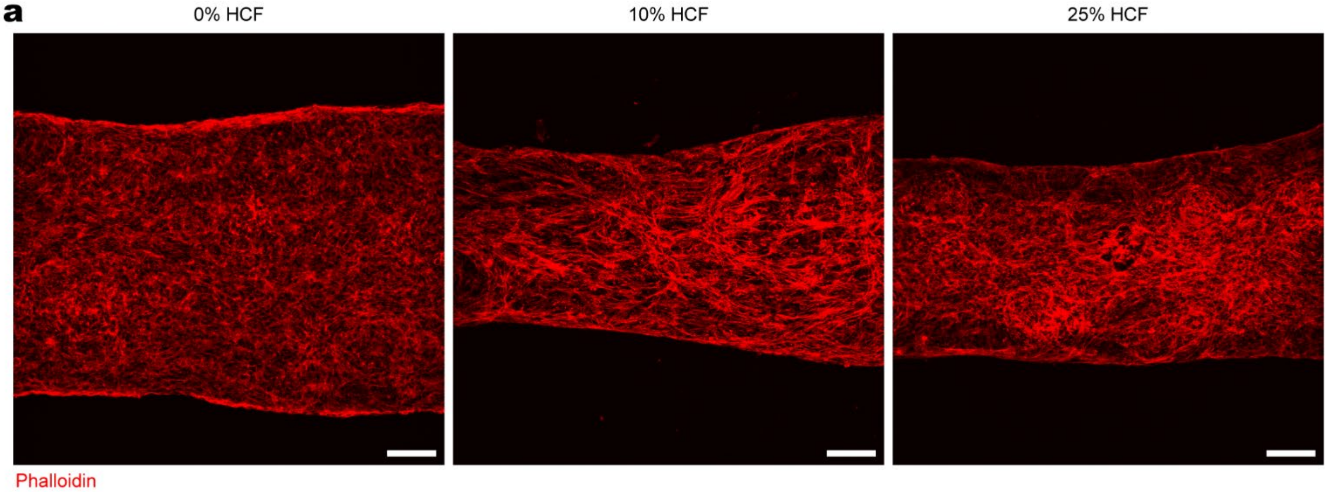


**Supplemental Data Fig. 4: Phalloidin staining of cells with the addition of HCFs in EHTs. a**, Representative confocal images from phalloidin stained EHTs with 0%, 10% and 25% HCFs. Scale bars: 100 μm.

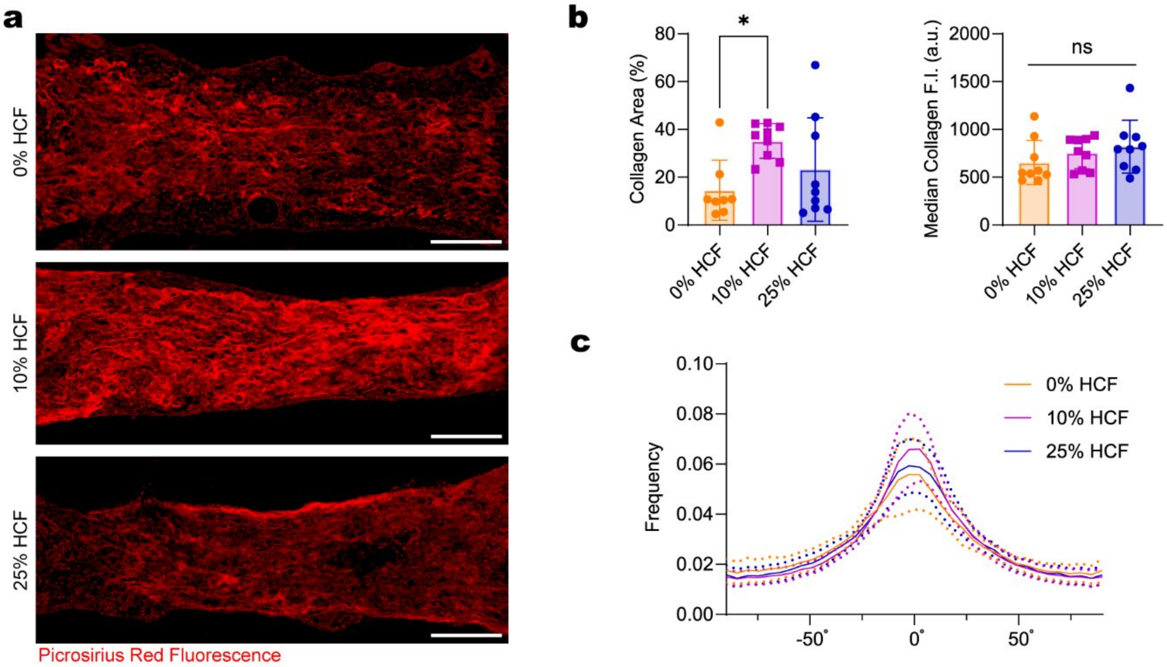


**Supplemental Data Fig. 5: The addition of 10% HCFs increases fibrillar collagen percent area, but not median fluorescent intensity.** **a**, Representative images of the auto-fluorescence of Picrosirius Red of 0%, 10%, and 25% HCF EHTs. Scale bars: 200 μm. **b**, Quantification of collagen percent area and median collagen fluorescent intensity from PSR auto-fluorescence. **c**, Quantification of collagen alignment of PSR through frequency distribution as a function of directionality. Solid lines represent mean values and dotted lines represent the standard deviation. Data are mean ± SD, $N = 3$, $n = 3$ tissues, ns = non-significant $*p < 0.05$, one-way ANOVA followed by Tukey’s *post hoc* test.

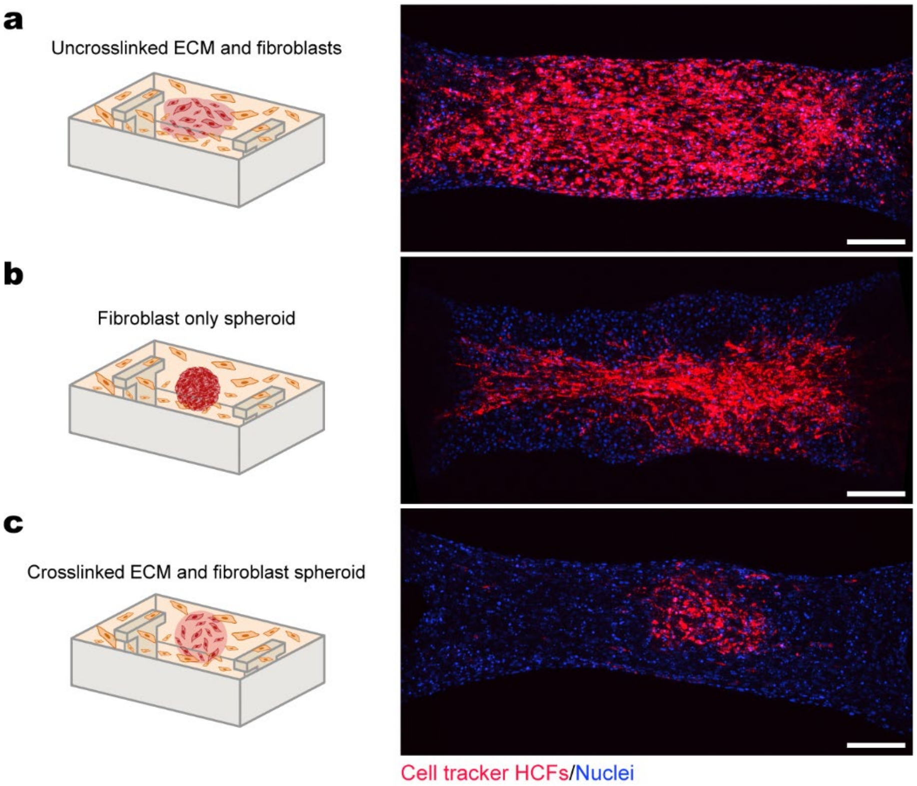


**Supplemental Data Fig. 6: Tuning the spatial retention of fibroblasts to create the F.F. EHT model.** Visualization by schematic (left column) and representative confocal image post-compaction (right column) of the migration and spatial retention of fibroblasts labelled with Dil-555 CellTracker (red) that were introduced into the EHTs using three different methods to create the fibrotic region in the F.F. EHT. **a**, Method of introduction by mixing fibroblasts with collagen and seeding the liquid HCF-gel solution into the center of a pre-crosslinked CM-gel solution. **b**, Method of introduction by generating a cell-only fibroblast spheroid and allowing it to compact prior to seeding the HCF-only spheroid into an uncrosslinked CM-gel solution. **c**, Method of introduction by mixing fibroblasts with collagen and allowing compaction into a cell-ECM spheroid over two days prior to seeding the HCF-ECM spheroid into an uncrosslinked CM-gel solution. Scale bars: 200 μm.

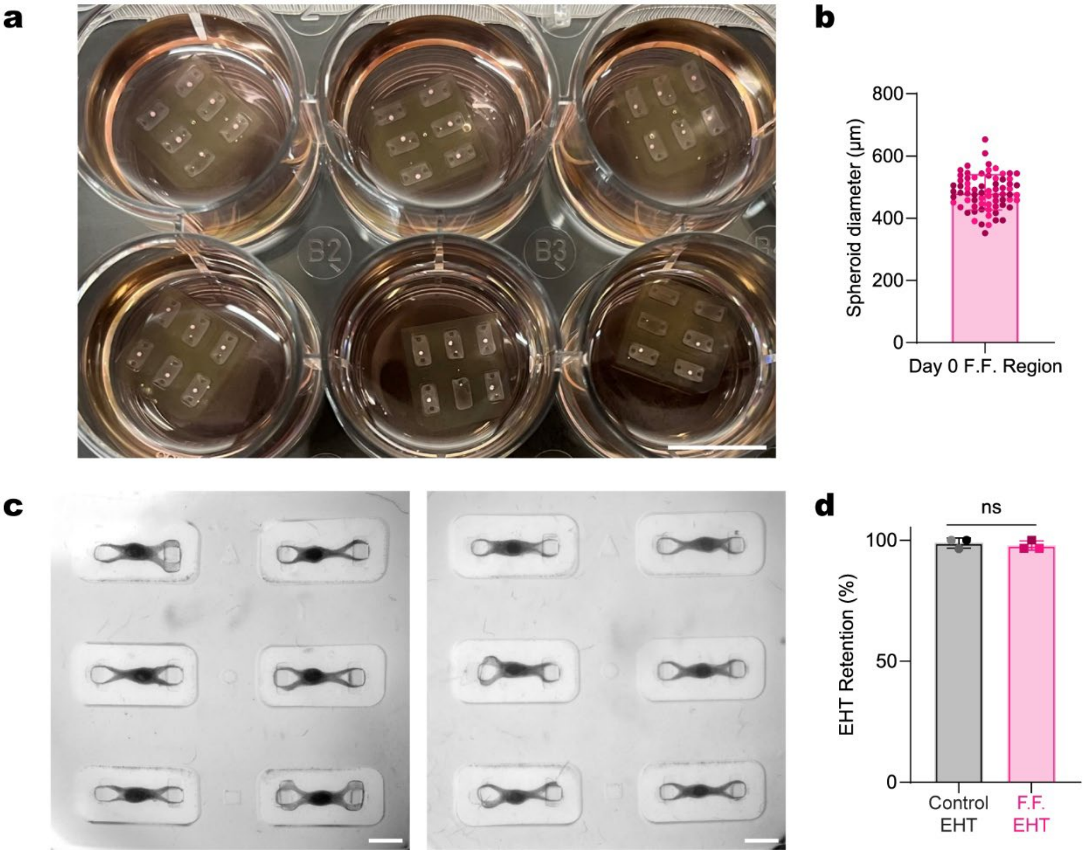


**Supplemental Data Fig. 7: F.F. EHT fabrication method is reproducible and has a high retention rate. a**, Representative image of a 12-well plate with F.F. EHTs seeded into the hydrogel mold on day 0 of culture. The fibrotic regions can be seen as the white dots in the center of each tissue. Scale bar: 1 cm **b**, Quantification of fibrotic spheroid diameter on day 0. Data are mean ± SD, $N = 3$, $n \geq 24$. **c**, Representative images of day 24 F.F. EHTs, highlighting the consistency in formation and the ease of visualization of the fibrotic region after fabrication. Scale bars: 1 mm. **d**, Quantification of EHT retention, the number of EHTs at day 24 over the number seeded, for both Control and F.F. EHTs from day 0 to final timepoint day 24. Data are mean ± SD, $N = 3$, Welch’s t-test with two-tailed criteria.

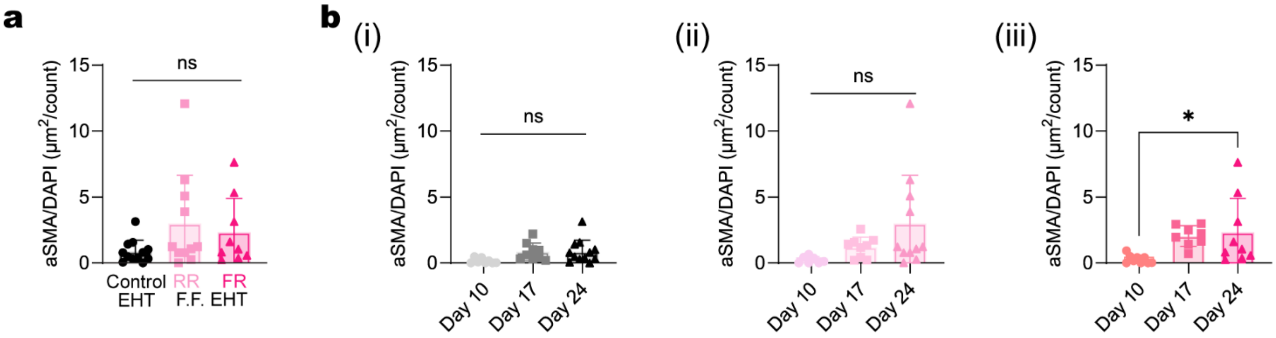


**Supplemental Data Fig. 8: The fibrotic region of the F.F. EHT has an increase in fibroblast activation marker α-smooth muscle actin (α-SMA) over time. a**, Quantification of the α-SMA expression normalized to nuclei count between Control EHTs and the RR and FR regions of F.F. EHTs on day 24. **b**, Quantification of α-SMA expression normalized to nuclei count over time for (i) Control EHTs, (ii) RR region, and (iii) FR region of F.F. EHTs. Data are mean ± SD, $N = 3$, $n \geq 3$ tissues, ns= non-significant, *$p < 0.05$, one-way ANOVA followed by Tukey’s *post hoc* test.

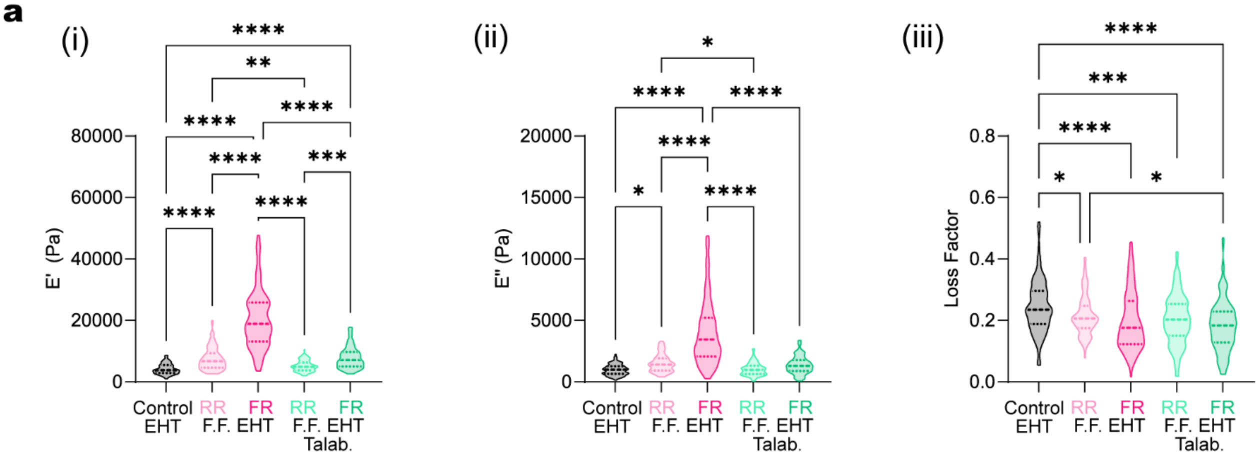


**Supplemental Data Fig. 9: FAP inhibitor decreases tissue stiffness. a**, Quantification of tissue stiffness (i) storage modulus, E’, (ii) loss modulus, E”, and (iii) loss factor ($\tan\delta$) measured through oscillatory AFM. Data are mean ± SD, N = 3, n = 3 tissues, *$p<0.05$, **$p<0.01$, ***$p<0.001$, ****$p<0.0001$, one-way ANOVA followed by Tukey’s *post hoc* test.

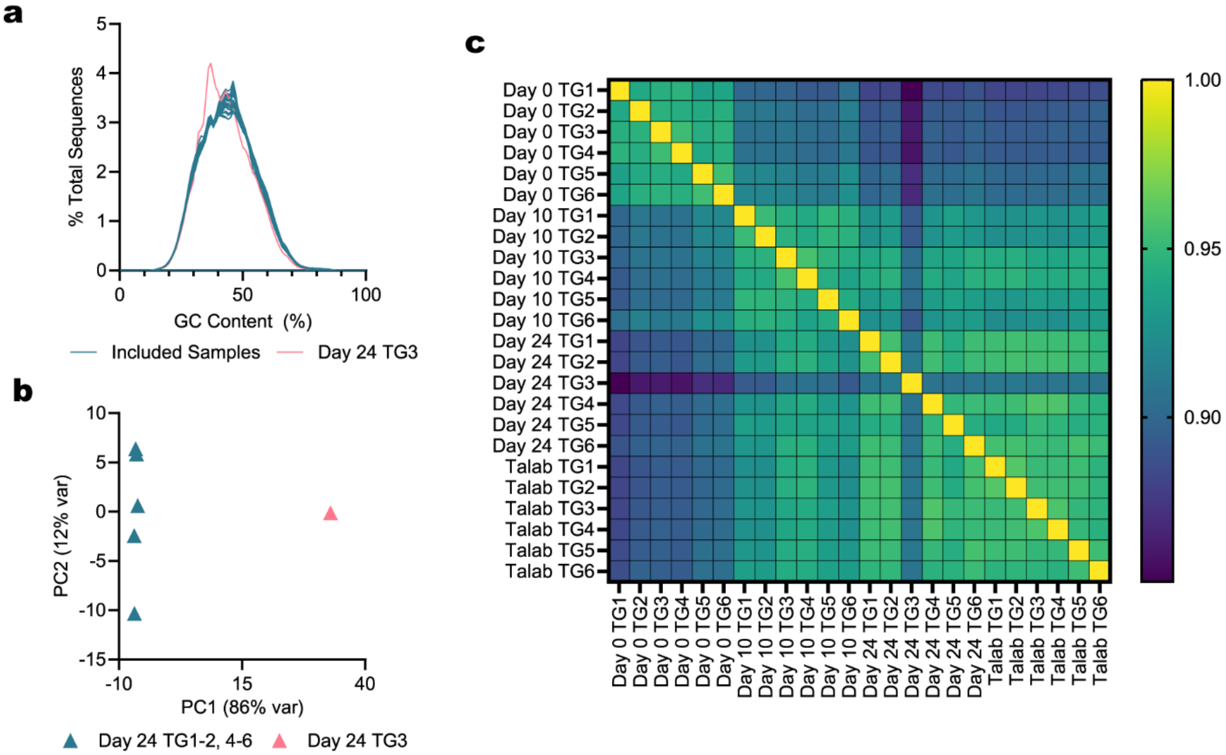


**Supplemental Data Fig. 10: Quality control identifies Day 24 Tissue Group 3 (TG3) as an outlier sample to be excluded from RNA sequencing analyses. a,** Per-read GC content distribution by sample, showing a left-shifted distribution for Day 24 TG3 (pink) relative to all other samples (blue). **b,** Principal component analysis of variance-stabilized counts from day 24 samples. **c,** Spearman’s rank correlation of variance-stabilized counts across all samples from each timepoint and talabostat treatment.

| Software | Version |
| --- | --- |
| BCL Convert | 4.3.6 |
| fqtk | 0.3.1 |
| fastp | 0.24.0 |
| STAR aligner | 2.7 |
| UMICollapse | 1.1.0 |
| RustQC | 0.2.1 |
| MultiQC | 1.33 |
| featureCounts (Subread) | 2.1.1 |
| R | 4.6.0 |
| DESeq2 | 1.53.2 |
| ClusterProfiler | 4.20.0 |
| MSigDB Hallmark Gene Set | 2026.1 |
| msigdbr | 26.1.0 |

**Supplemental Table 1**. Software and dataset versions used in RNA sequencing analysis.

| Sample | Input Reads | Mapped Reads | Unique Mapped Reads | Multiple Mapped Reads | Mapping Rate |
| --- | --- | --- | --- | --- | --- |
| Day 0 TG1 | 16,206,398 | 15,934,008 | 14,520,666 | 1,413,342 | 98.32% |
| Day 0 TG2 | 15,811,564 | 15,477,403 | 14,135,012 | 1,342,391 | 97.89% |
| Day 0 TG3 | 19,513,048 | 19,055,719 | 17,292,446 | 1,763,273 | 97.66% |
| Day 0 TG4 | 20,302,044 | 19,989,996 | 18,213,937 | 1,776,059 | 98.46% |
| Day 0 TG5 | 19,945,268 | 19,566,437 | 17,843,777 | 1,722,660 | 98.10% |
| Day 0 TG6 | 19,364,091 | 19,060,861 | 17,393,949 | 1,666,912 | 98.43% |
| Day 10 TG1 | 19,315,211 | 18,991,472 | 17,558,406 | 1,433,066 | 98.32% |
| Day 10 TG2 | 20,215,386 | 19,911,944 | 18,375,878 | 1,536,066 | 98.50% |
| Day 10 TG3 | 18,731,269 | 18,443,515 | 17,069,958 | 1,373,557 | 98.46% |
| Day 10 TG4 | 19,828,335 | 19,474,307 | 17,988,708 | 1,485,599 | 98.21% |
| Day 10 TG5 | 19,345,969 | 18,947,654 | 17,414,291 | 1,533,363 | 97.94% |
| Day 10 TG6 | 18,729,492 | 18,453,596 | 17,071,734 | 1,381,862 | 98.53% |
| Day 24 TG1 | 18,330,986 | 18,036,546 | 16,634,855 | 1,401,691 | 98.39% |
| Day 24 TG2 | 18,800,193 | 18,425,935 | 16,915,147 | 1,510,788 | 98.01% |
| Day 24 TG3* | 19,142,341 | 11,032,721* | 10,021,577* | 1,011,144* | 57.64%* |
| Day 24 TG4 | 19,684,474 | 19,388,080 | 17,846,652 | 1,541,428 | 98.49% |
| Day 24 TG5 | 17,095,952 | 16,840,032 | 15,524,648 | 1,315,384 | 98.50% |
| Day 24 TG6 | 18,799,330 | 18,505,392 | 17,112,996 | 1,392,396 | 98.44% |
| Talabostat TG1 | 19,243,114 | 18,907,341 | 17,473,486 | 1,433,855 | 98.26% |
| Talabostat TG2 | 19,803,733 | 19,505,515 | 18,020,655 | 1,484,860 | 98.49% |
| Talabostat TG3 | 18,708,707 | 18,439,307 | 16,970,687 | 1,468,620 | 98.56% |
| Talabostat TG4 | 19,582,699 | 19,173,151 | 17,587,965 | 1,585,186 | 97.91% |
| Talabostat TG5 | 20,002,335 | 19,681,109 | 18,161,478 | 1,519,631 | 98.39% |
| Talabostat TG6 | 18,913,116 | 18,630,639 | 17,232,960 | 1,397,679 | 98.51% |
| **Average** | **18,975,627** | **18,328,028** | **16,849,245** | **1,478,784** | **96.60%** |

**Supplemental Table 2. Sample depth and alignment statistics.** RNA sequencing sample read numbers and mapping rates from STAR alignment prior to filtration and UMI-based deduplication. *Mapped reads, uniquely mapped reads, multiply mapped reads and mapping rate from Day 24 TG3 were statistical outliers as assessed by ROUT test ($Q = 1\%$).
